# Magnetic Resonance Thermometry-based validation of liver tumor microwave ablation computational modeling

**DOI:** 10.64898/2026.12.11.773205

**Authors:** Nino Avetikovi, Ida Burgers, Mariana De Melo Antunes, Manon Desclides, Luigi Nardone, Pierre Bour, Thibaut Faller, Nestor Pallares-Lupon, Bruno Quesson, Olaf Dietrich, Max Seidensticker, Jean-Luc Battaglia, Valéry Ozenne

## Abstract

**Background:** Microwave ablation (MWA) is an established minimally invasive treatment for focal liver tumors, yet accurately predicting the extent of the coagulation zone remains challenging using device-specific treatment charts alone. Local recurrence can therefore result from incomplete coverage of the target volume. Computational modelling could enable patient-specific ablation planning, but clinical translation requires validation against spatially and temporally resolved temperature measurements acquired under physiologically relevant, *in vivo* conditions.

**Purpose:** The current study critically evaluates a simplified finite-element MWA model against retrospective volumetric Magnetic Resonance (MR) thermometry data acquired both ex vivo and *in vivo*.

**Materials and methods:** *Ex vivo* bovine (N=24) and *in vivo* porcine (N=39) livers were ablated under MR guidance using an MR-compatible microwave system. Temperature monitoring was performed with phase mapping based on the proton-resonance-frequency-shift (PRFS) method. An automated pipeline was developed to map simulated temperature fields onto the experimental MR-thermometry grid for voxel-wise comparison. Model parameters were calibrated using a separate set of ablation experiments and subsequently evaluated on an independent validation set. For *in vivo* cases, MR-derived and simulation-derived ablation zones were compared with post-procedural T1-weighted lesion segmentations using the Dice similarity coefficient and sensitivity.

**Results:** In *ex vivo* experiments, mean absolute error (MAE) between experimental and simulated temperatures ranged from 1.81 to 5.96 °C for target temperatures between 60–100 °C. The *In vivo* model achieved a cohort-wide MAE of 2.93 ± 0.70 °C (mean ± SD) across the cohort, with good qualitative spatiotemporal agreement. Lesion prediction improved when using simulation-derived dosimetry compared with MR thermometry-derived ablation estimates, with a Dice similarity coefficient of 0.78 [0.69–0.80] vs. 0.61 [0.58–0.69] and a sensitivity of 0.83 [0.78–0.89] vs. 0.74 [0.60– 0.83] (median [Q1, Q3]).

**Conclusion:** 3D validation and calibration of MWA thermal modelling based on volumetric MR thermometry has been demonstrated. The proposed retrospective modelling framework improved lesion prediction relative to MR thermometry-based dosimetry alone.

## Introduction

Percutaneous thermal ablation has emerged as an effective treatment strategy for patients with oligometastatic liver disease or early-stage hepatocellular carcinoma (HCC)^1,2,3,4^. These minimally invasive procedures induce localized heating of pathological tissue to cytotoxic temperatures, ultimately leading to coagulative necrosis and irreversible tumor destruction. Amongst different heating modalities, microwave ablation (MWA) has gained momentum for treating liver malignancies^5,6,7^.

MWA systems generate spatially heterogeneous heating patterns that depend on the characteristics of the ablation system, probe position, and tissue environment^8,9^.Consequently, the clinical success of MWA relies on precise probe placement and appropriate treatment settings to achieve complete tumor destruction with adequate safety margins, while minimizing damage to surrounding healthy tissue^10,11,12^. Using currently available clinical tools, such as manufacturer datasheets, it remains difficult to account for inter-patient variability in lesion formation arising from differences in anatomy, vascularization, and other physiological factors^13,14,15^. As a result, local recurrence occurs in approximately 6-30% of cases due to incomplete coverage of the target zone^16,17,18,19^.

Magnetic resonance thermometry (MRT) enables real-time monitoring of tissue heating during thermal ablation, providing quantitative information to support intra-procedural assessment of treatment extent. MRT is based on the proton-resonance-frequency-shift (PRFS) method^20,21,22^, which links temperature-induced chemical shift to phase changes measured using gradient-echo (GRE) acquisitions. Although Öcal et al. and Hensen et al. demonstrated that MRT-based thermal-dose predictions are reliable markers of treatment outcomes, accurate thermometry during MWA remains technically challenging. Indeed, electromagnetic interference from the ablation system^23,24^, respiratory motion ^25,26^, limited spatial resolution^26,27^, and, in particular, susceptibility artifacts induced by tissue boiling compromise temperature measurements and thermal-dose estimation^28^. Recent studies have proposed correction strategies, but these artifacts remain a major challenge in practice^29,30,31,32^.

On the other hand, computational modeling offers a complementary approach for predicting tissue heating and thermal injury, with the potential to support personalized treatment planning^33,34,35,36,37^, and, when combined with MRT, to ultimately enable model-assisted intra-procedural guidance^25,38,39^. A variety of modelling strategies has been developed, ranging from simplified heat source formulations^40,41,42^ to complex patient-specific simulations^43–45^, integrating temperature-dependent tissue properties and patient-specific geometry. Beyond differences in model complexity, approaches also vary in how they describe heat transport within perfused tissue. The Pennes bioheat equation remains the most widely used formulation, whereas porous-media and variable-porosity models have been introduced to better capture the contribution of vascular heat transport ^46,47^.

The reliability of these models, however, rests on the quality of their validation. Most studies perform validation *ex vivo* or in phantoms, comparing simulated and measured ablation diameters or volumes in sectioned tissue, or against temperature measurements from localized probes^33^. These approaches provide either geometric endpoints or spatially sparse temperature measurements and therefore offer limited insight into the spatiotemporal evolution of the thermal field. *In vivo* validation, which is essential for capturing the effects of perfusion and realistic tissue anatomy, remains comparatively rare and is typically based on comparison between simulated ablation zones and post-procedural CT or MRI segmentations^43,44^. Although such comparisons assess the final extent of tissue injury, they do not directly evaluate the thermal processes responsible for lesion formation. Indeed, detecting modeling inaccuracies requires validation against spatiotemporally resolved temperature measurements.

In this context, MR thermometry offers a uniquely powerful alternative: it provides real-time, volumetric, quantitative temperature maps throughout the ablation, capturing the full spatiotemporal thermal process. To our knowledge, only two *ex vivo* studies^48,49^ have evaluated MWA simulations against MRT-derived temperature fields. *In vivo* validation has been reported for laser-induced thermal therapy in a canine brain model^50^, but MWA simulations have not yet been validated in perfused liver.

The purpose of this study is to evaluate a simplified microwave ablation model against *ex vivo* and *in vivo* retrospective MR thermometry data and assess its performance from ablation zone prediction. To this end, a pipeline was designed for automatic comparison between finite-element simulations and volumetric MR thermometry data. For each ablation, the simulated temperature field was efficiently mapped voxel-wise onto the experimental grid, enabling direct three-dimensional validation of the model. A subset of the experimental data was used to calibrate model parameters through minimization of the mean absolute error (MAE) between simulated and measured temperatures within a region of interest. The validation was performed on a held-out dataset, using temperature-based metrics and lesion size comparison against a radiological surrogate segmented on post-contrast T1-weighted (T1w). To our knowledge, this study provides the first *in vivo* validation of a MWA model using three-dimensional temperature fields.

## Materials and Methods

Figure 1 provides an overview of the pipeline designed to automatically register simulated temperature fields to MRT data and compare them voxel-wise. The individual steps of the pipeline are described in the following section. Part of the data have been presented in previously published work ^30,51^, and are summarized below.

**Figure 1:**
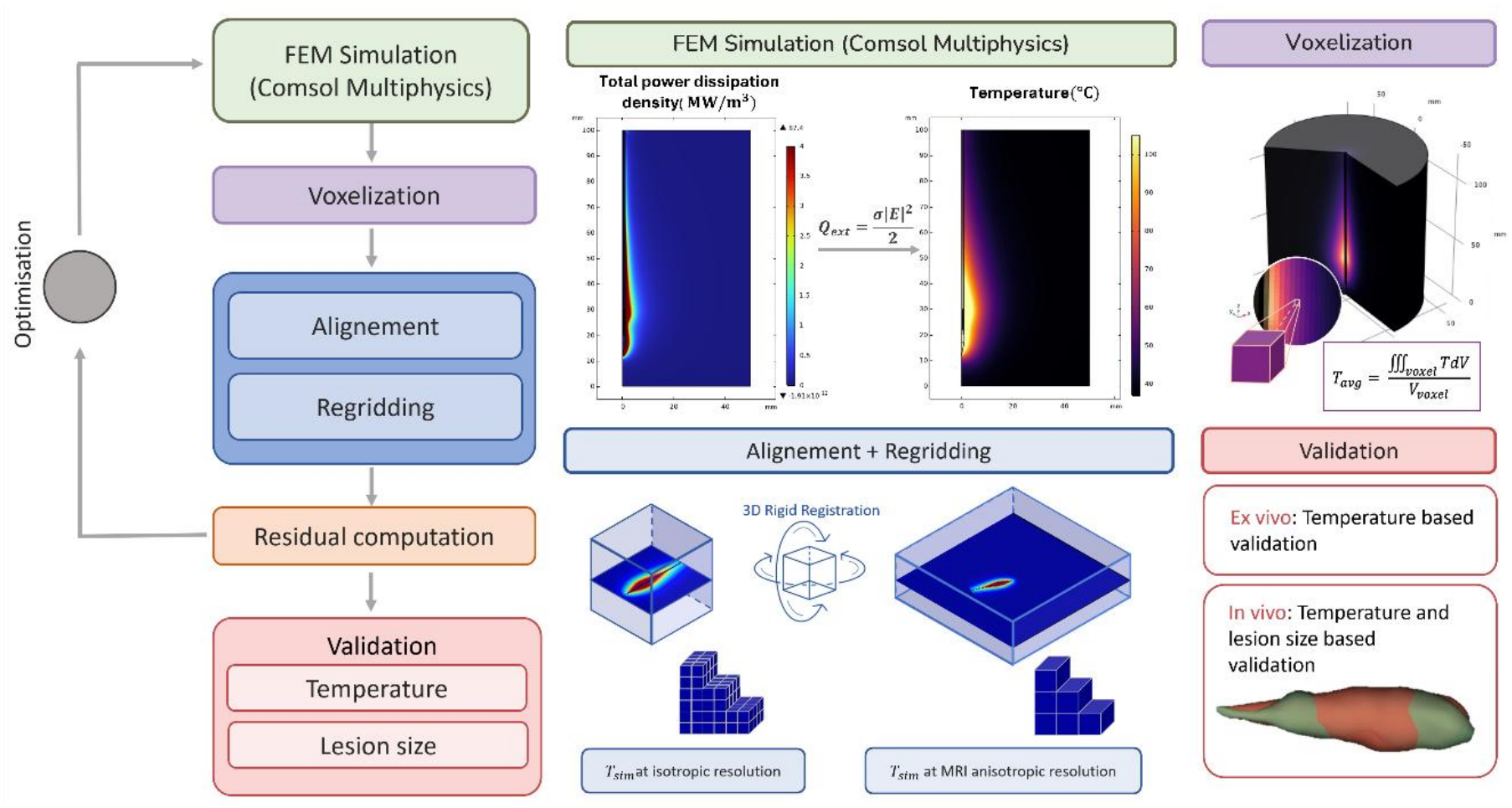
Schematic of the processing pipeline used to map finite-element (FE) temperature simulations onto the MRI acquisition space. A 2D axisymmetric FE model with an adaptive triangular mesh is first solved in a reference computational domain (green panels). The resulting temperature field is then reconstructed into 3D uniform voxel grid (purple panels), spatially transformed to match the geometry of the MRI acquisition, and finally resampled onto the voxel grid of the MR thermometry sequence (blue panels). This enables direct, voxel-wise comparison between simulated and experimentally measured temperature distributions and residual computations. Optimization was performed on a dedicated dataset to identify the microwave heating power assigned as the port boundary condition and the blood perfusion rate for *in vivo* cases. The calibrated model was validated on a validation set based on the temperature for *ex vivo* cases and based on temperature and ablation zones for *in vivo* cases (red panels).

### *Ex vivo* data

Ten ex vivo bovine liver samples were used within five hours postmortem to perform ablations. They were first maintained in a cold storage and warmed up in the MR room until reaching a tissue temperature of 18°C.

### *In vivo* data

*In vivo* experiments were performed in twelve pig livers, following European rules for animal experimentation, approved by the Ethics Committee for Animal Experimentation of Bordeaux No. 50 (CEEA50, France), and complying with the ARRIVES guidelines. After sedation by intramuscular injection of Ketamine (10-20 mg/kg), acepromazine (0.1 mg/kg), and Buprénorphine (9 µg/kg), the animal was anesthetized with an intravenous injection of Propofol (1-2mg/kg). It was intubated and ventilated at 15 breaths per minute using an MR-compatible ventilator (Aestivia, General Electric, Fairfield, CT, USA) and placed in the MRI scanner in the supine position. Continuous breathing of isoflurane (1.5%-3%) in a mixture of air/oxygen 50/50 helped maintain anesthesia. Intra-arterial pressure and cardiac rhythm were monitored (Carescape, General Electric, Fairfield, CT, USA).

### MWA ablation setup

Both *ex vivo* and *in vivo* experiments were conducted using an MR-compatible MWA system (MedWaves Avecure, Medwaves, San Diego, CA, USA) operating at 902–928 MHz frequencies and a microwave power up to 40 W. The generator was connected via a shielded waveguide to a 14-gauge microwave antenna (AveCure 14 Gauge Probe Medium Antenna, MedWaves, San Diego, CA, USA) consisting of an uncooled needle with a 14 cm usable length and a 2 mm diameter. The probe was inserted percutaneously under MRI guidance. Ablations were conducted in temperature-control mode with pulsed output power. The generator frequency was automatically adjusted.

In the ex vivo experiments, the positioning of the MWA antenna was carefully adjusted to avoid large vessels that could influence the ablation. MWAs were conducted using a full-factorial design with three target temperatures (60, 80, and 100 °C) and four ablation durations (5:00, 7:30, 10:00, and 15:00 min). Each experiment was performed twice, resulting in a total of 3 × 4 × 2 = 24 MWAs. For *in vivo* experiments, three to four ablations were performed per pig at different anatomical locations. All procedures were performed at a target temperature of 80 °C for 7.5 min, for a total of 39 ablations.

### Imaging setup and MR-thermometry acquisition

#### Ex vivo

All procedures were performed on a 1.5 T whole-body MRI system (Magnetom SolaFit, Siemens Healthineers, Erlangen, Germany) with a closed-bore design (inner bore diameter: 70 cm). The built-in spine coil array was used for signal reception. During the ablation, temperature was monitored using a segmented multi-slice GRE EPI sequence (GRAPPA 2, TE 19 ms, FA 40°, TR 47 ms, bandwidth per voxel: 953 Hz); the slice orientation was chosen paraxial, aligned with the microwave antenna as shown in Supplementary Figure 1a. The in-plane spatial resolution was 2.3×2.3 mm^2^, with 3 mm slice thickness and 1.5 mm inter-slice gap between the 13 acquired slices. The temporal resolution was 3.6 s. At each time step, 13 slices of 128×128 voxels (212,992 spatial samples) were recorded. The acquisition started one minute before the ablation (baseline) and continued for 2 minutes after the end of heating.

#### In vivo

PRFS-based MR thermometry was acquired dynamically on both 1.5 T and 3 T MRI scanners (Magnetom Avanto Fit, Aera and Prisma, Siemens Healthineers, Erlangen, Germany) using a segmented multi-slice GRE EPI sequence (GRAPPA 2, TE 15/11 ms, minimal TR 45/45 ms, FA 40/30°, bandwidth per voxel: 815/953 Hz for 1.5/3 T, respectively). The in-plane spatial resolution was 2.3×2.3 mm^2^, with 3 mm slice thickness and 1.5 mm inter-slice gap between the acquired slices. To freeze the motion, acquisitions were performed under respiratory gating during the most stable part of exhalation (∼1 s), thereby reducing spatial coverage to 7 slices. The image update rate was equal to the respiratory period (∼0.2 Hz). The stack of slices was acquired in paracoronal or parasagittal orientation (i.e., rotationally invariant to B0-axis) to minimize through-plane motion as shown in Supplementary Figure 1b. The spine coil and a loop coil positioned on the abdomen and surrounding the device insertion point were used for data acquisition. At the end of the experiment, gadoteric acid (0.5 mmol/kg, Clariscan Gé, GE Healthcare) was injected intravenously, and 3D T1-weighted images were acquired 5 min after injection to visualize the non-perfused volumes, using: FA 10°, resolution 1.2 × 1.2 × 1.2 mm^3^, FOV 380 × 310 × 125 mm^3^, TE 2.16/2.2 ms, TR 4.49/4.56 ms, for 1.5/3 T, respectively. The hypointense area in T1-weighted images was manually segmented, and its volume was recorded (“T1w ablation zone/lesion”).

### Temperature and thermal dose calculation

Phase images were first temporally unwrapped and corrected for spatiotemporal drift^52^. Temperature maps were then obtained using the PRFS method, which describes the linear relationship between the phase change Δφ with respect to a reference phase φ_*ref*_ and temperature increase Δ*T*:

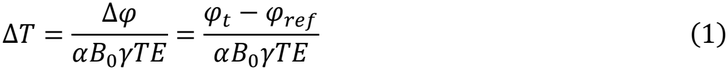

With 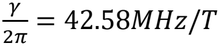 the gyromagnetic ratio, *α* = −0.0094*ppm*/°C the PRFS coefficient, and TE the echo time in seconds.

A temporal first-order low-pass Butterworth filter (cut-off 0.04 Hz) was applied on temperature variations. The cumulative Thermal Dose (TD) was computed based on the Sapareto–Dewey equation^53^, considering an equivalent dose of 240 min at 43°C (CEM43). The ablated volume is referred to as “MRT ablation zone/lesion”.

### Computational modeling

In microwave ablation, tissue heating arises from the interaction between the electromagnetic (EM) field radiated by the antenna and the surrounding tissue. The oscillating field induces rapid rotation of polar water molecules and the resulting dielectric losses are deposited in the tissue as heat. The ablation process can therefore be modeled by coupling EM wave propagation with bioheat transfer. Under time-harmonic conditions, the propagation of microwave radiation in tissue is governed by the vector Helmholtz equation:

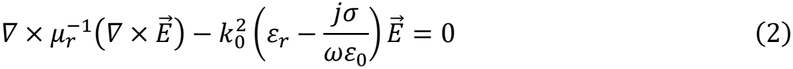

With 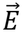 the electric field generated by the microwave antenna (V/m), μ_*r*_ the relative permeability, *ε*_*r*_ the relative permittivity, σ the effective electrical conductivity (S/m), *ω* = 2π*f* (rad/s) the angular frequency with *f* = 915 (MHz) the operating frequency, 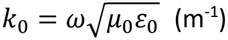 the free space wavenumber and *ε*_0_ = 8.854 × 10^−12^ (F/m) the permittivity of free space.

The microwave source was modeled by a coaxial port boundary condition assigned at the antenna feed, which delivered the specified input power while absorbing the outgoing reflected waves. A first-order scattering boundary condition was applied to the outer surface of the computational domain to minimize spurious reflections and approximate an open boundary.

The temperature rise in tissue caused by the absorption of electromagnetic energy was described using the Pennes bioheat equation, one of the most widely used models of heat transfer in biological tissue:

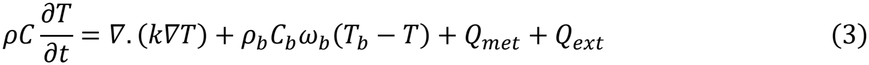

Where *ρ* is the tissue density (kg/m^3^), *C* is the specific heat capacity (J.kg^-1^.K^-1^), *k* is the thermal conductivity (W.m^-1^.K^-1^) and T is the temperature of the tissue (K). *ρ*_*b*_, *C*_*b*_, *T*_*b*_ and represent the density, heat capacity, temperature, and blood perfusion rate (s^-1^), respectively. *Q*_*met*_ is the metabolic heat source (W/m^3^), and *Q*_*ext*_ the external heat source supplied by EM field. The metabolic contribution being small relative to other terms, it can be neglected.

The external heat source can be derived from the specific absorption rate (SAR):

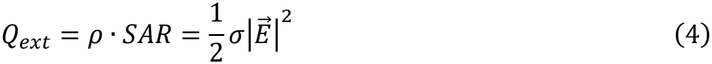

SAR(W/kg) represents the EM power absorbed per unit mass. The outer boundaries of the computational domain were assumed to be thermally insulated. The effect of thermal exposure on tissue necrosis was quantified using the cumulative equivalent minutes at 43°C (CEM43), consistent with dosimetry used for MR thermometry data.

Numerical modeling was performed using COMSOL Multiphysics (Version 6.4). Under the assumption of tissue homogeneity, the rotational symmetry of the ablation antenna could be exploited allowing the problem to be formulated in a two-dimensional axisymmetric geometry. The computational domain was defined as a 100 mm × 45 mm rectangular region in the axial and radial directions, respectively, with the antenna positioned along the axis of symmetry. It was discretized using a graded triangular mesh, with element size increasing from 0.03 mm at the antenna surface to 5.3 mm at the outer boundary, for a total of 20,913 elements. Mesh convergence was assessed against coarser and finer meshes, with characteristics are presented in Supplementary Table 1; relative to the finest mesh, the selected discretization yielded a whole-field mean absolute temperature difference of 0.38 °C, negligible compared with the experimental uncertainty of MR thermometry as shown in Supplementary Figure 2.

Tissue dielectric and thermal properties were obtained from the literature^54–57^ and assumed constant. They are summarized in Table 1. In the literature, the constitutive properties of liver tissue are generally described as varying gradually with temperature below the onset of water vaporization, but changing markedly as the temperature approaches 100 °C ^55,58–61^. Given that *in vivo* procedures were performed with antenna feedback control maintaining 80 °C temperature at the sensor location, with peak MR-thermometry measured temperatures of 87 °C, substantial property changes were expected to remain confined to a thin region adjacent to the applicator. Indeed, in the corresponding simulations, 80°C isotherm extended at most 2 mm radially from the applicator. Moreover, the available empirical formulations are derived almost exclusively from *ex vivo* measurements, and their transferability to perfused tissue is, to our knowledge, unverified. Temperature-dependent empirical formulations were therefore not included in the present model. Temperature- and damage-dependent perfusion models have also been proposed^56,62,63^, but benchmarking them was beyond the scope of this study. The effect of these simplifications will be addressed in future work.

**Table 1.** Material properties and operating conditions used in the coupled electromagnetic–bioheat simulation.

| **Symbol** | **Parameter** | **Value** | **Unit** |
|---|---|---|---|
| **Electromagnetic — excitation** |  |  |  |
| ***f*** | Microwave frequency | 915 | MHz |
| ***P<sub>in</sub>*** | Input microwave power | 0-40 | W |
| **Liver tissue** |  |  |  |
| ***ε<sub>r</sub>*** | Relative permittivity — swine, *in vivo* | 53 | — |
| ***σ*** | Electrical conductivity — swine, *in vivo* | 1.0 | S m<sup>−1</sup> |
| ***ε<sub>r</sub>*** | Relative permittivity — bovine, *ex vivo* | 48 | — |
| ***σ*** | Electrical conductivity — bovine, *ex vivo* | 1.2 | S m<sup>−1</sup> |
| ***ρ*** | Density | 1079 | kg m<sup>−3</sup> |
| ***c<sub>p</sub>*** | Specific heat capacity at constant pressure | 3540 | J kg<sup>−1</sup> K<sup>−1</sup> |
| ***k*** | Thermal conductivity | 0.52 | W m<sup>−1</sup> K<sup>−1</sup> |
| **Perfusion — blood (Pennes term)** |  |  |  |
| ***ρ<sub>b</sub>*** | Density | 1000 | kg m<sup>−3</sup> |
| ***c<sub>b</sub>*** | Specific heat capacity | 3639 | J kg<sup>−1</sup> K<sup>−1</sup> |
| ***T<sub>b</sub>*** | Arterial blood temperature | 37 | °C |
| ***ω<sub>b</sub>*** | Blood perfusion rate | 0.015 (fitted) | s<sup>−1</sup> |

*Dielectric properties are evaluated at 915 MHz and held constant during heating; blood perfusion is likewise treated as temperature-independent.*

The ablation antenna was modeled according to the manufacturer’s specifications. Because the delivered power was not reported by the system, the value assigned to the port boundary condition was identified retrospectively by calibration against the experimental data. Indeed, the MedWaves generator requires the operator to specify a temperature set point (60–120 °C) and a treatment duration; the controller then modulates power level, pulse duration, and frequency (902–928 MHz) autonomously to reach and maintain that set point. Calibration thus provided the effective power corresponding to each programmed condition. For simplicity, the simulations used the center frequency of the generator’s operating band, 915 MHz. Temperature feedback from the integrated sensor was reproduced in the model through the ON/OFF strategy described by Liang et al ^64^. The onset and the end of heating were estimated from the MR thermometry acquisitions and used to define the simulated heating interval.

The electromagnetic problem was solved in the frequency domain and the bioheat transfer problem in the time domain, both using the MUMPS (MUltifrontal Massively Parallel Sparse) direct linear solver. The 2D axisymmetric finite element solution was revolved around the symmetry axis to reconstruct the 3D temperature distribution, which was then interpolated onto a 1 mm^3^ voxel grid. Computations were performed on a server equipped with an Intel® Xeon® Gold 6248R CPU @ 3.00 GHz (96 threads) and 881 GB of RAM.

In addition, two *in vivo* cases were modeled using a complementary three-dimensional geometry with explicitly represented vasculature, treating the computational domain as a multi-compartment medium. The corresponding methodology is detailed in the Supplementary Information, Supplementary Figure 3 and Supplementary Table 2.

### Alignment

The simulated temperature fields were registered to the MRT data using 3D rigid registration. Registration was performed in Advanced Normalization Tools (ANTs) with mutual information as the similarity metric^65^. The simulated maps were then downsampled to match the experimental voxel resolution, enabling direct voxel-wise comparison between simulated and measured temperature maps. Because the alignment is obtained automatically, this approach avoids the operator dependence associated with manual positioning of the simulated field.

### Quality control

A quality-control procedure was implemented to exclude voxels presenting noisy or artifact-corrupted temperature evolution. The masking process combined three complementary criteria, all derived from the MR data alone and therefore independent of the simulation output. First, the needle tip and insertion point were manually identified. Using the obtained landmarks, a spatial mask encompassing the antenna and its vicinity was created (defined by a 3.5 cm radial distance and a 1 cm extension beyond the needle extremities), in order to capture the relevant heating region. A second mask was generated from the magnitude images using a signal-to-noise ratio (SNR) threshold, removing background and low-signal voxels, particularly those adjacent to the metallic probe. A third mask was derived using a standard-deviation analysis to identify measurements with abnormal temporal fluctuations.

The intersection of the three masks was used to define a set of valid voxels Ω, over which the mean absolute error (MAE) between experimental and simulated temperature maps was computed:

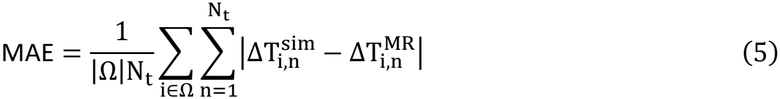

In addition, the time-averaged absolute error (TAAE) was computed voxel-wise to provide spatial maps of the discrepancy between experiment and simulation.

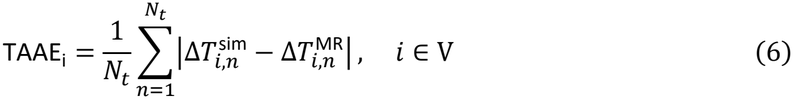

where *N*_*t*_ is the number of dynamic acquisitions, 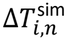 and 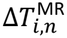 are the simulated and measured temperature changes at voxel *i* and time frame *n*, and V the set of voxels in the imaged volume. Experimental temperature maps were filtered before comparison with the simulations to reduce the influence of measurement noise.

### Model calibration framework

Calibration was performed by exhaustive grid search, minimizing the MAE between experimental and simulated temperature maps within a masked region of interest. For each configuration (*ex vivo* and *in vivo*), parameters were identified on a dedicated calibration dataset and validated on independent ablation cases.

#### Ex vivo

Only the input power was calibrated, over the range 5-40 W in 1 W increments, corresponding to the nominal generator settings specified by the manufacturer. The experiments were performed in two independent sessions; thus, for each temperature set point (60, 80, and 100 °C), two acquisitions were available for each treatment duration. Calibration was performed using the 5:00-, 7:30-, and 10:00-min acquisitions (6 of 8 acquisitions per temperature set point, corresponding to 18 of 24 ablations overall). Each acquisition was optimized independently, resulting in six power estimates per temperature set point. The median of these estimates was retained as the calibrated input power for that set point. The resulting calibrated powers were then used, without further adjustment, to simulate the held-out 15-min acquisitions (two per temperature set point, six in total), yielding a 75%/25% calibration–validation split.

#### In vivo

Blood perfusion was calibrated jointly with the input power. Input power was sampled from 10 to 40 W in 2 W increments, while the blood perfusion rate was sampled over a literature-based range derived from the IT’IS database^54^: *ω*_*blood*_= 0.005, 0.010, 0.015, and 0.020 s^−1^. The calibration-evaluation split was determined based on signal quality: 3 of the 39 acquisitions had sufficient signal-to-noise ratio for reliable parameter identification, whereas the remaining acquisitions were substantially corrupted by artifacts. These three high-quality acquisitions were therefore used for calibration, and the resulting optimal power-perfusion parameter pair was fixed and applied without further adjustment to the remaining 36 acquisitions for evaluation. The identifiability of the joint power-perfusion parameterization was assessed separately using a dedicated sensitivity analysis as shown in Supplementary Figure 4.

In both cases, splitting was performed at the ablation/subject level rather than at the measurement-point level to prevent information leakage, as measurements from the same heating event are strongly correlated (across time points and spatial locations).

### *In vivo*: Lesion size comparison to post-ablation T1-weighted images

The cumulative thermal dose was computed using the Sapareto–Dewey equation^53^ and thresholded at an equivalent dose of 240 min at 43 °C (CEM43).

MRT- and simulation-derived ablation zones were spatially aligned using ANTs rigid registration, with the post-ablation lesion segmentations obtained from T1w images, which served as the radiological reference standard. Prior to comparison, the MRT-derived zones (native resolution 2.3 × 2.3 × 3.0 mm^3^) and the simulation-derived zones (computed on a 1 mm^3^ grid) were interpolated to the T1w voxel resolution (1.2 × 1.2 × 1.2 mm^3^). The simulation-derived zones were additionally masked with the liver segmentations to restrict the lesion estimate to the hepatic parenchyma. Spatial overlap with the reference segmentation was then quantified using the Dice similarity coefficient (DSC) and sensitivity.

### Statistical testing

Statistical analyses were performed on a per-case paired basis to compare DSC and sensitivity between lesions derived from MR thermometry and simulation. Specifically, the thermometry-derived and simulated lesions were assessed against the same post-ablation reference segmentation, thereby enabling paired comparisons between the two approaches.

Experimental and simulated values were compared using two-sided Wilcoxon signed-rank tests. Paired differences were summarized as Hodges–Lehmann estimates with 95% confidence intervals. Agreement between simulated and reference lesion volumes was assessed using Bland-Altman analysis, Pearson’s correlation coefficient (*r*), Spearman’s rank correlation coefficient (ρ), and Lin’s concordance correlation coefficient (CCC).

## Results

### A. Computation time

The total time required to compare simulated data with experimental data is shown in Table 1. The simulation duration and the computation time required to start COMSOL were generally invariant to the ablation duration (about 30-35 s in total). The time required to export voxel data and align the simulation increases with the simulation/ablation duration. The total simulation time was about 15-35% shorter than the acquisition time.

The time required to optimize the antenna settings ranged from 1 to 3 hours, depending on the number of repetitions.

### B. Ablation characterization based on *ex vivo* data and spatiotemporal agreement

Model calibration was performed using the 5:00-, 7:30-, and 10:00-min ablation protocols, establishing a mapping between the target heating conditions and the corresponding input power. Supplementary Table 3 reports the optimal power, calibration MAE, and number of data points for each experiment, where the number of data points is defined as the number of valid voxels multiplied by the acquisition duration. Across all experiments, (mean ± SD) 150,157 ± 87,348 data points were used for optimization and 574,648 ± 113,535 for validation.

For target temperatures of 60, 80, and 100 °C, the calibrated input powers were (mean ± SD) 11.50 ± 1.97 W (median 12.5 W), 15.83 ± 3.18 W (median 16 W), and 23.17 ± 2.32 W (median 23 W), respectively. The corresponding calibration MAE was 2.63 ± 0.74 °C at 60 °C, 2.70 ± 0.48 °C at 80 °C, and 3.96 ± 1.31 °C at 100 °C. To assess the generalizability of the calibrated parameters under the same heating target, the median power values were used to simulate the 15-min heating protocol. The resulting validation MAE was 3.26 ± 1.26 °C at 60 °C, 3.08 ± 0.40 °C at 80 °C, and 4.91 ± 0.76 °C at 100 °C and are summarized in Table 3.

**Table 2.** Computation time of the processing steps for increasing ablation duration.

| **Ablation duration** | **Acquisition duration** | **Number of repetitions** | **COMSOL connection overhead** | **Simulation duration** | **Data export duration (voxelization)** | **Alignment and regridding** | **Total duration** | **Computing time per repetition** |
|---|---|---|---|---|---|---|---|---|
| **5 min** | 525 s (8:45 min) | 146 | 14 s | 17 s | 210 s | 90 s | 331 s (5:31 min) | 2,26 s |
| **7.5 min** | 655 s (10:55 min) | 182 | 14 s | 18 s | 357 s | 136 s | 525 s (8:45 min) | 2,88 s |
| **10 min** | 860 s (14:20 min) | 239 | 13 s | 19 s | 441 s | 150 s | 602 s (10:02 min) | 2,51 s |
| **15 min** | 1144 s (19:04 min) | 318 | 13 s | 21 s | 741 s | 180 s | 955 s (15:55 min) | 3,00 s |

**Table 3.** *Ex vivo* model optimization and validation results grouped by the target temperature.

| **Target Temperature (°C)** | **MAE fit (°C) (mean ± std)** | **MAE validation (°C) (mean ± std)** | **MAE: fit & validation (mean ± std)** | **Heating power (W) (mean ± std)** | **Heating power (W) (median)** |
|---|---|---|---|---|---|
| **60** | 2.63 ± 0.74 | 3.26 ± 1.26 | 2.79 ± 0.84 | 11.50 ± 1.97 | 12.5 |
| **80** | 2.78 ± 0.48 | 3.08 ± 0.40 | 2.85 ± 0.46 | 15.83 ± 3.18 | 16 |
| **100** | 3.96 ± 1.31 | 4.91 ± 0.76 | 4.20 ± 1.22 | 23.17 ± 2.32 | 23 |

Figures 2 and 3 illustrate the spatiotemporal agreement between experimental and simulated temperatures for a representative calibration case and a representative validation case, respectively. In each case, a local 5 × 5 voxel ROI was selected to quantify the error within a homogeneous region, yielding an MAE of 1.91 °C for the calibration case (Fig. 2) and 2.94 °C for the validation case (Fig. 3). In both examples, the simulated and MRT-derived temperature patterns were in good qualitative agreement, as illustrated by the temporal temperature traces. The error distribution is nevertheless spatially heterogeneous, with local absolute errors exceeding 5 °C in several voxels, predominantly those adjacent to the antenna; the error decreases progressively with increasing distance from the applicator. Experimental noise is most apparent during the 5-min ablation.

**Figure 2:**
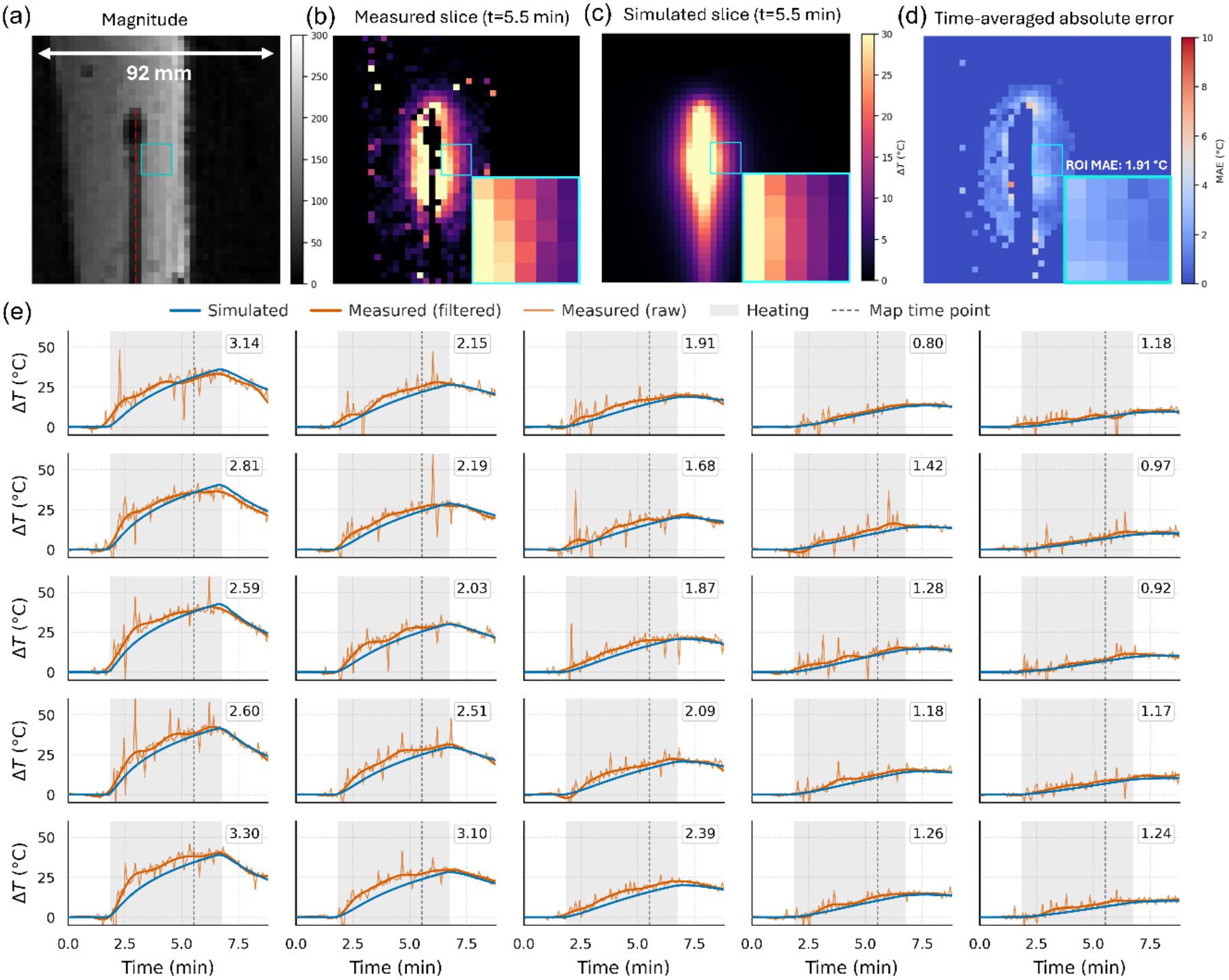
Representative *ex vivo* calibration case (target temperature 60 °C, heating duration 5 min). (a) MR thermometry magnitude image centered on the ablation probe. (b) Measured temperature map and (c) simulated temperature map in the same slice at a representative time point (repetition 90, t = 5min30 s after the start of the acquisition). (d) Voxel-wise time averaged absolute error (TAAE) between simulated and measured temperature changes displayed within the quality-controlled region Ω. (e) Temperature as a function of time, simulated (blue) and measured (orange), for each voxel of the 5 × 5 region of interest outlined in blue in (a)-(d); Subplots are arranged to match the spatial layout of the ROI. The MAE of each voxel (°C), is given in the upper right corner of the corresponding plot, the grey dashed line marks the timepoint shown in (b) and (c).

**Figure 3:**
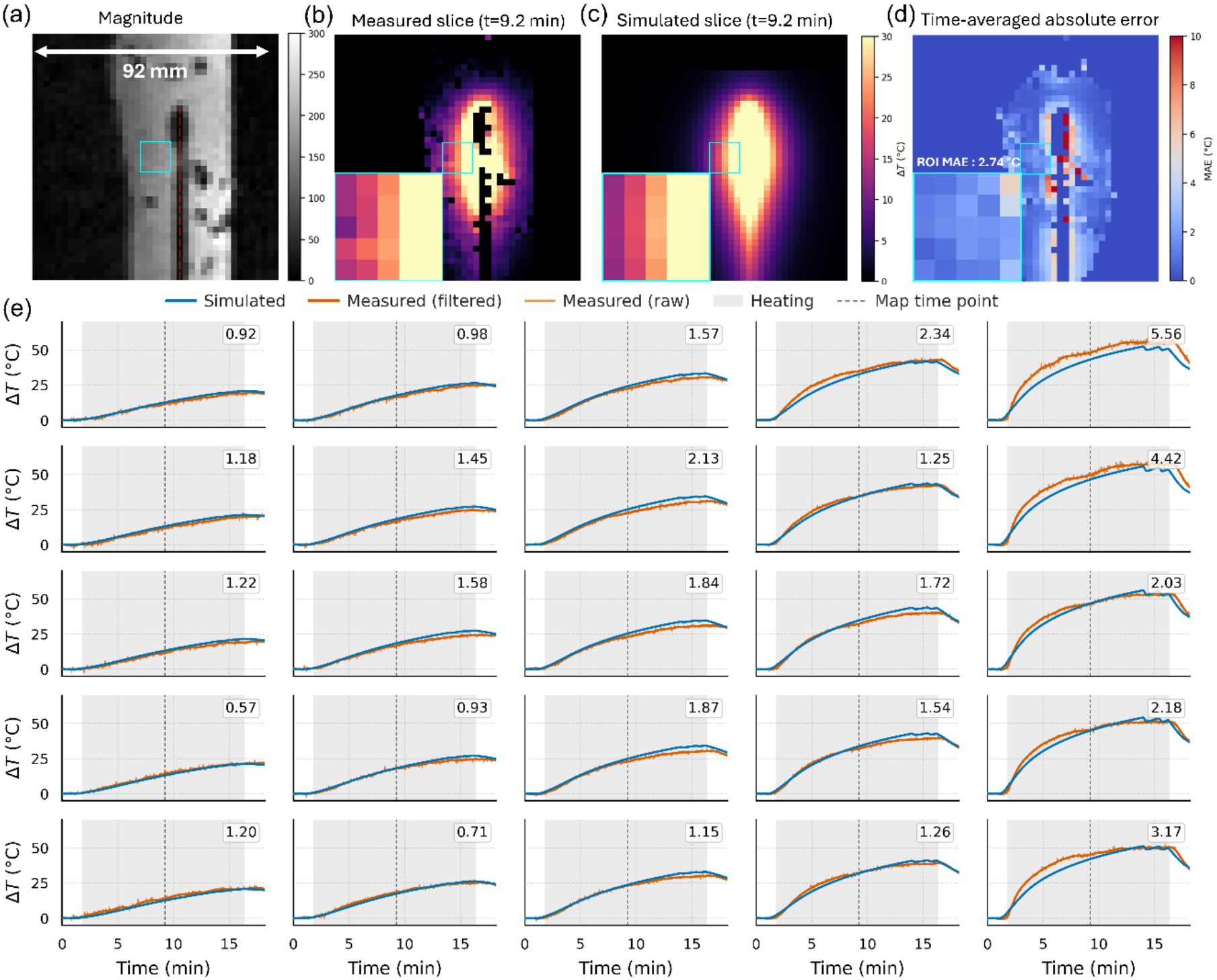
Representative *ex vivo* validation case (target temperature 60 °C, heating duration 15 min). Display conventions are the same as in Figure 2.

Supplementary Figures 5 and 6 present two additional cases (target temperatures of 60 and 100 °C) and illustrate the impact of incorporating the generator’s feedback-control mechanism. In the 15-min validation cases, two distinct regimes are apparent: (i) an initial heating phase characterized by a rapid temperature rise, followed by (ii) a regulation phase during which the manufacturer’s feedback-control system stabilizes the temperature. Without feedback control, the simulations overestimate the temperature during the second phase. Incorporating an ON/OFF feedback-control model substantially improves agreement across both regimes and, in particular, reproduces the transition between them, reducing the local MAE from 3.35 to 1.98 °C for the 60 °C target and from 8.80 to 1.80 °C for the 100 °C target. The benefit of feedback modelling is therefore more pronounced at higher target temperatures.

Supplementary Figure 7 further illustrates the spatial distribution of simulation-experiment discrepancies. Residual errors are predominantly localized along the applicator and at tissue heterogeneities, particularly blood vessels.

### C. *In vivo* ablation modeling and comparison with *in vivo* measurements

Of 39 ablations, 9 (23%) MR thermometry acquisitions were excluded because of low SNR, folding artifacts, radiofrequency artifacts, or a combination of these, since they affect the acquisition globally and therefore preclude voxel-wise analysis. Of the 30 remaining ablations, 8 (26%) were acquired at 3 T. All retained acquisitions subsequently underwent voxel-wise quality-control screening to identify and exclude individual voxels affected by local artifacts.

Following calibration, all *in vivo* ablation simulations were performed using a power setting of 30 W and a perfusion rate of 0.015 s^−1^. Figure 4 illustrates the temporal evolution of MR-thermometry- and simulation-derived temperature fields for a representative *in vivo* calibration case (Pig 11, Ablation 1). Figure 5 and Supplementary Figure 8 show two independent validation cases. The corresponding case-specific MAE values were 2.19, 2.73, and 2.64 °C, with local ROI-based values of 2.34, 2.40, and 2.36 °C, respectively.

**Figure 4:**
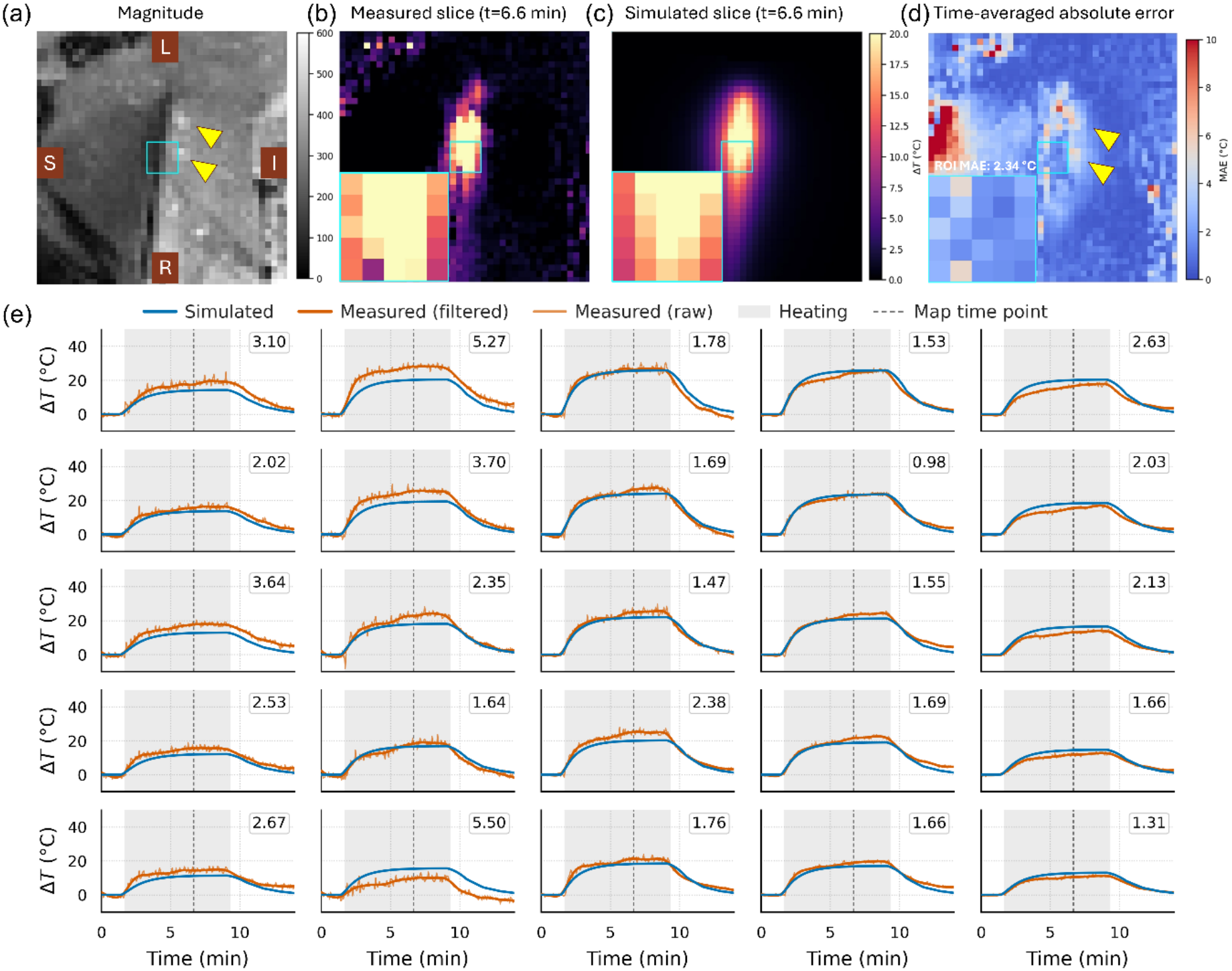
Representative *in vivo* calibration case (3T, Pig 11, Ablation 1). (a) MR thermometry magnitude image in the coronal plane, centered on the ablation probe with anatomical orientation labels are overlaid. (b) Measured and (c) simulated temperature maps in the same slice at a representative time point (repetition 90, t = 6.6 min after the start of acquisition). (d) Voxel-wise time-averaged absolute error (TAAE) between simulated and measured temperature changes, displayed without quality-control masking to preserve anatomical context. (e) Temperature as a function of time, simulated (blue) and measured (orange), for each voxel of the 5 × 5 region of interest outlined in blue in (a)-(d); the subplots are arranged to match the spatial layout of the ROI. The MAE of each voxel (°C) is given in the upper-right corner of the corresponding panel, and the grey dashed line marks the time point shown in (b) and (c). Yellow arrows indicate blood vessels in the magnitude image (a) and the corresponding local error increase in the TAAE map (d).

**Figure 5:**
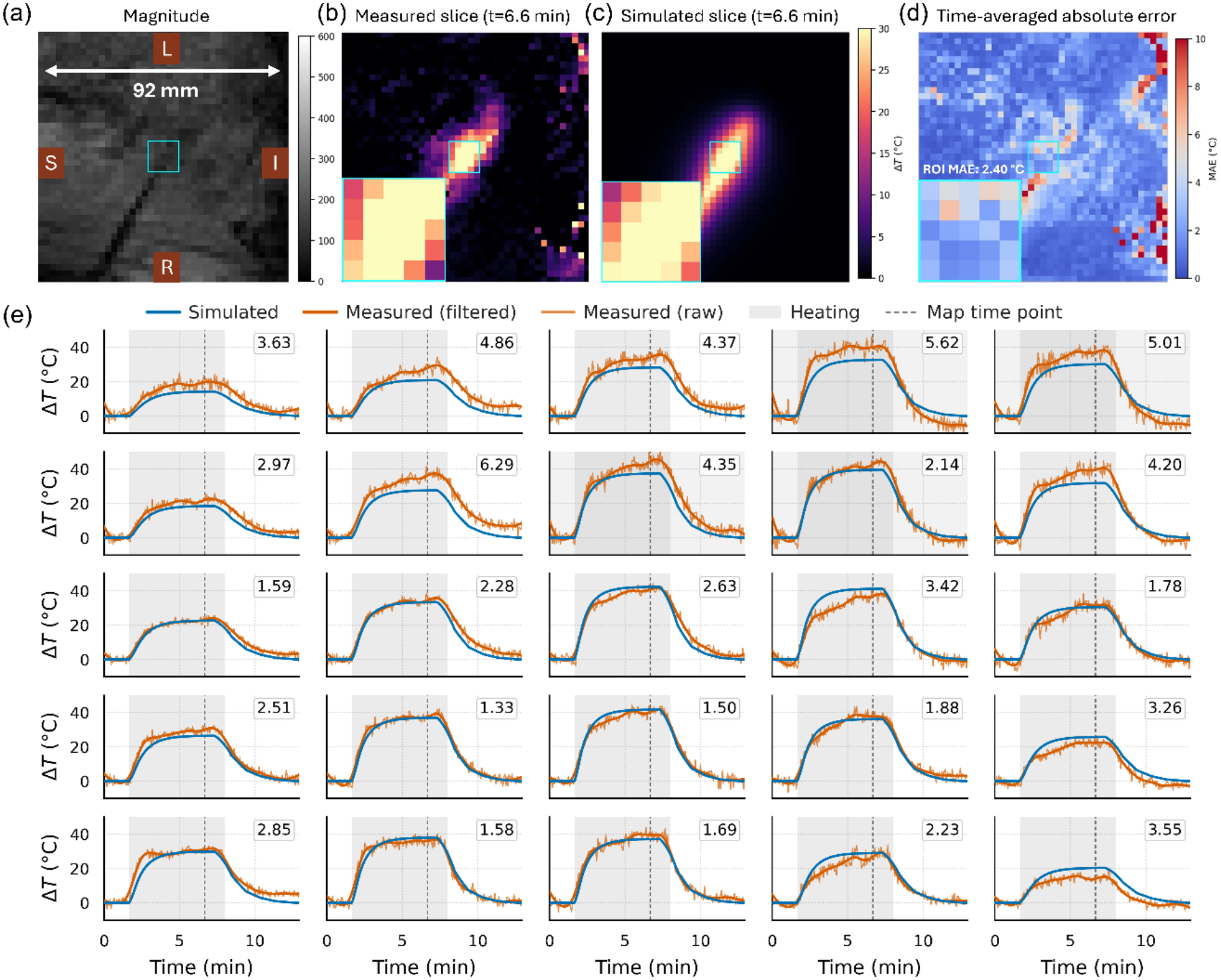
Representative validation case (1.5T Pig 6, Ablation 2). (a) Magnitude image with ROI. (b) Measured and (c) simulated temperature maps at t = 6.6 min. (d) Voxel-wise TAAE. (e) Temporal profiles for each ROI voxel, simulated (blue) and measured (orange). Display conventions are the same as in Figure 4.

Overall, the forward model reproduces the spatial and temporal dynamics of the measured temperature distributions with good fidelity. Across the full *in vivo* dataset, the case-wise MAE is 2.93 ± 0.70 °C (mean ± SD). However, the pooled voxel-wise absolute error distribution (n = 8,782,618) is noticeably right-skewed, with a median of 1.99 °C, mean of 2.80 °C and a 95th percentile of 8.19 °C as shown in Supplementary Figure 9c. The mean therefore overstates the typical voxel-wise agreement. Supplementary Figure 9a illustrates representative residual discrepancies that persist after quality-control screening. These take the form of localized spatial and temporal events occurring in MR-thermometry measurements.

Figure 6 shows examples of simulation-derived ablation zones alongside radiological reference segmentations from post-ablation T1-weighted imaging, with high Dice scores (> 0.7). The 3D renderings and corresponding 2D views indicate that the simulated lesion shape is generally accurate in planes perpendicular to the applicator and towards the probe tip, whereas the simulation slightly overestimates lesion extent along the needle axis. Three challenging cases are presented in Supplementary Figure 10: some lesions were fragmented (Suppl. Fig. 10A) or distorted (Suppl. Fig. 10B), likely resulting from mechanical deformations following needle removal, and in some cases distinct ablation zones partially overlap (Suppl. Fig. 10C).

**Figure 6:**
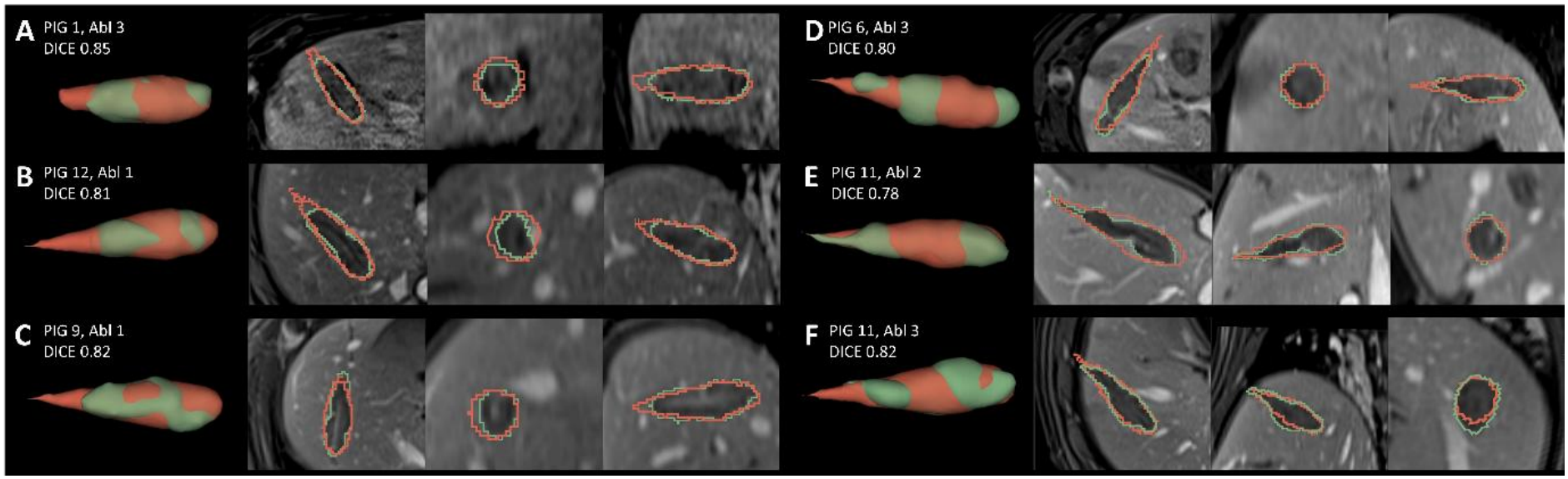
Ablation volume comparison: T1w post-ablation imaging-based (green) and simulation-derived (red) lesions overlaid on post ablation gadolinium-enhanced T1w images. A 3D rendering of the lesions is displayed on the left, followed by axial, coronal and sagittal views. The displayed lesions were associated with high Dice score (>0.75).

Figure 7 summarizes the segmentation-agreement metrics. The simulation-derived lesions achieved a median Dice coefficient of (median [IQR]) 0.78 [0.69-0.80] and a sensitivity of 0.83 [0.78-0.89], compared with 0.61 [0.58-0.69] and 0.74 [0.60-0.83], respectively, for the MRT-derived lesions. The paired differences were statistically significant, indicating that the simulation-based approach predicts the ablation zone more accurately than MR-thermometry-based dosimetry.

**Figure 7.**
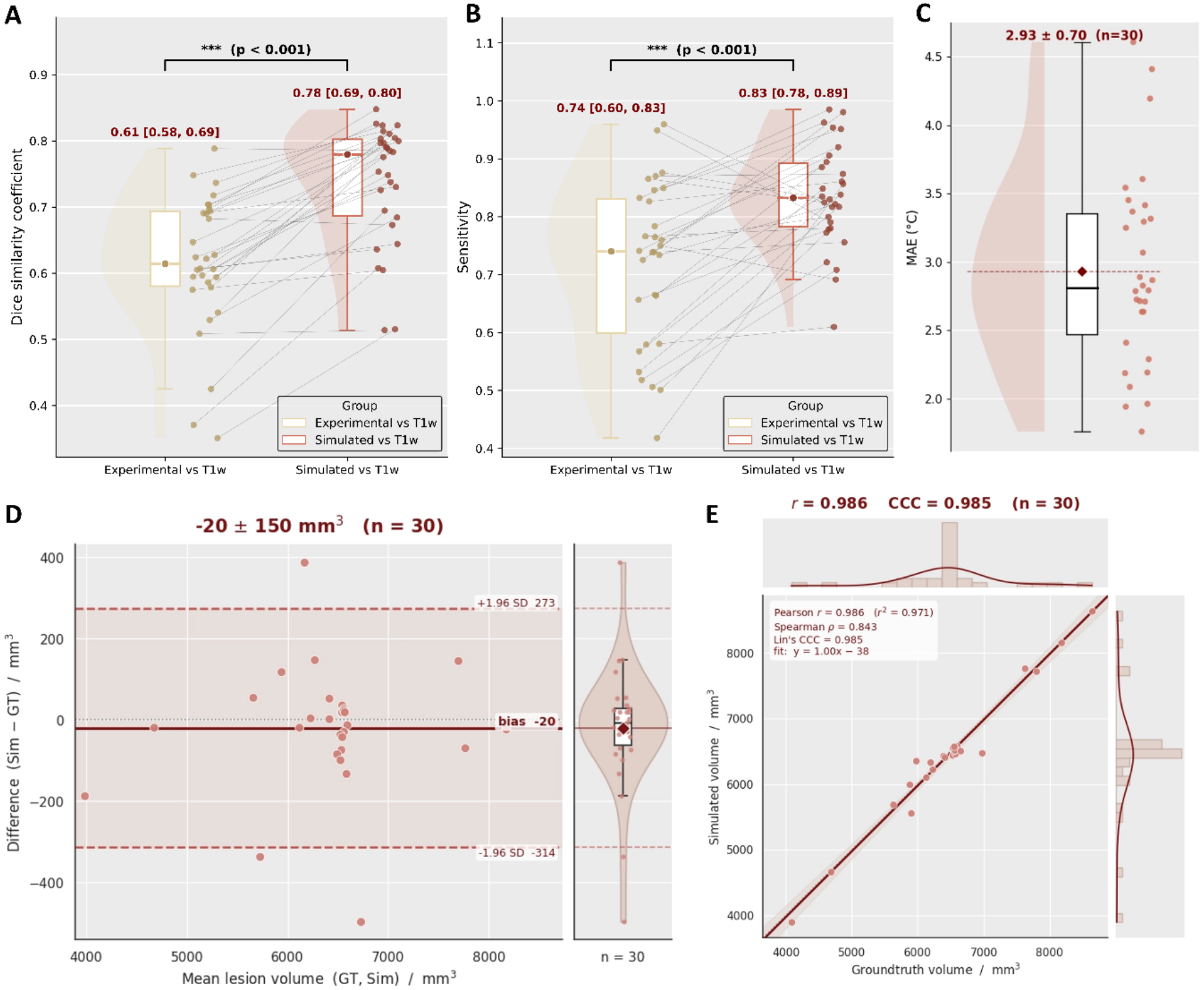
Paired comparison of MRT-based vs simulation-derived ablation volumes agreement against T1w reference. (A). Dice similarity coefficient (DSC) and **(B)** sensitivity of experimental (MRT–derived) and simulated ablation volumes relative to post-ablation imaging segmentations (reference standard). Metrics were computed for N = 30 independent cases and treated as paired, since both the thermometry-derived and the simulated lesion were compared against the same reference segmentation for each ablation. Half-violins show kernel density estimates; boxes indicate the median and interquartile range. Grey lines connect paired measurements from the same case. Values above each group are median [Q1, Q3]. Groups were compared using a two-sided Wilcoxon signed-rank test (*** p < 0.001). Hodges–Lehmann estimates of the median paired difference (simulated − experimental) were +0.123 (95% CI +0.092 to +0.154) for DSC and +0.121 (95% CI +0.064 to +0.173) for sensitivity. **(C)** Mean absolute error (MAE) between simulated and measured (experimental) temperatures within the masked treatment region across *in vivo* cases (2.93 ± 0.70 °C, n = 30). **(D)** Bland-Altman analysis of agreement between simulated and ground-truth lesion volumes (n = 30). The difference (Simulated − Ground truth) is plotted against the mean of the two measurements; mean bias = −20 mm^3^, with limits of agreement of −314 to +273 mm^3^ (±1.96 SD). The marginal box plot (right) shows the distribution of paired differences. **(E)** Correlation between simulated and ground-truth lesion volumes (n = 30), showing strong linear agreement (Pearson’s r = 0.986, spearman = 0.843, concordance correlation coefficient CCC = 0.985) with regression line and 95% confidence band

Bland-Altman analysis of lesion volumes shows a mean bias of −20 mm^3^ between simulated and reference volumes, with 95% limits of agreement ranging from −314 to +273 mm^3^ (±1.96 SD). Simulated and reference lesion volumes were strongly correlated, with Pearson’s (r = 0.986), Spearman’s (*ρ*= 0.843), and Lin’s concordance correlation coefficient (CCC) = 0.985.

Supplementary Table 4 summarizes, for each *in vivo* case, the temperature MAE, the Dice coefficient, and the sensitivity of the simulation- and MRT-derived lesions, together with the number of voxels used to compute the agreement.

### Vascular heat-sink effects

To quantify the impact of vascular heat-sink effects, an additional sub-study compared a 3D two-compartment model incorporating segmented vasculature with a 2D axisymmetric model assuming a homogeneous tissue environment. Figure 8 shows the measured and simulated temperature distributions in the presence of vascular heat-sink effects. Within the perivascular region, the mean absolute error decreases from 5.47 to 3.63 °C (dataset 1, -34%) and from 5.39 to 2.22 °C (dataset 2, -59%) when vasculature is explicitly modeled. The time-averaged absolute error shows that the improvement is concentrated where segmented vasculature is present rather than distributed across the field. In addition, Supplementary Figure 11 represents temporal temperature profiles within perivascular region voxels. The 3D model reproduces the localized reduction in heating adjacent to the vessels and more closely matches the measured spatial temperature distribution within the ROI. Despite this substantial local improvement in temperature prediction, the effect on the global Dice coefficient was limited. The Dice coefficient remained unchanged at 0.68 in dataset 1 and at 0.80 in dataset 2 (Suppl. Fig. 12).

**Figure 8.**
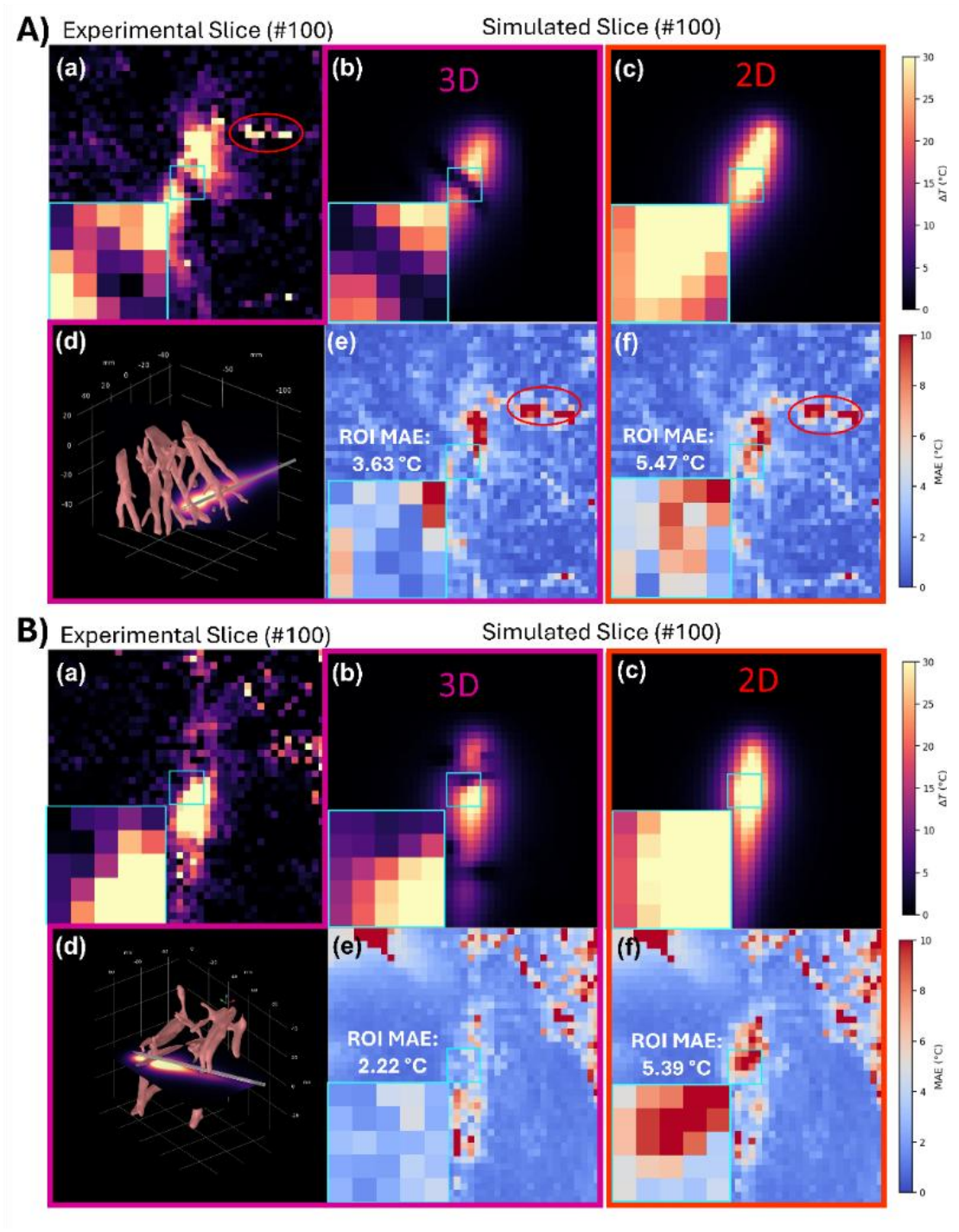
Comparison between measured and simulated temperature distributions in the presence of vascular heat-sink effects. Two ablations are shown: **(A)** 1.5T Pig 5, ablation 2, and **(B)** 1.5 Pig 6, ablation 3. For each ablation, the panels show: (a) MR thermometry–measured temperature increase at 6 min 30 s after the start of the ablation (Repetition #100), in a slice intersecting a perivascular region; (b) the corresponding temperature-increase map simulated using the 3D multi-compartment model, which explicitly resolves the vascular geometry; (c) the temperature-increase map predicted by the 2D axisymmetric model, which does not account for vascular structures; (d) a 3D rendering of the segmented vasculature (pink) and antenna (grey), with the simulated temperature field shown on a cut plane adjacent to the ablation probe; and (e, f) voxel-wise time-averaged absolute error between simulation and measurement over the heating period for the 3D model (e) and 2D axisymmetric model (f), respectively. Cyan boxes indicate a 5 × 5-voxel region of interest (ROI) within the perivascular region, shown enlarged in the lower-left inset of each panel. The corresponding mean absolute error within the ROI is reported in (e) and (f).

## Discussion

This study presents a pipeline for the automatic comparison of finite-element MWA simulations with volumetric MR thermometry measurements. The pipeline maps simulated temperature fields voxel-wise onto the experimental grid with minimal user intervention, enabling direct volumetric validation of the computational model against spatially resolved measurements. Heating power was calibrated retrospectively from the experimental data using a grid-search strategy, together with the perfusion rate for the *in vivo* cases, and the calibrated parameters were then evaluated on independent datasets. The model was compared against 54 datasets: 24 *ex vivo* and 30 *in vivo*, each with a different needle placement and an independent experimental setup, indicating that the approach is not tied to a particular operator or configuration and can be applied across a range of conditions.

### Computational time

Computation time scaled primarily with the ablation duration. The most time-consuming step was the interpolation of the finite-element solution from the tetrahedral mesh to a voxelized grid and the subsequent export of the 3D temperature volumes from COMSOL. This step, implemented via the COMSOL Java API, was found to be inefficient and dominated the processing time. Overall, the runtime remained of the same order of magnitude as the corresponding ablation duration. These results suggest that near-real-time use may be feasible; however, achieving true real-time performance would require streaming temperature simulations at each time step rather than exporting the full solution only at the end of the simulation.

### *Ex vivo* ablation modeling

Simulation calibration on *ex vivo* data allowed us to characterize the heating power for each programmed heating setting. The calibrated input powers increased monotonically with target temperature (11.50 ± 1.97, 15.83 ± 3.18, and 23.17 ± 2.32 W for 60, 80, and 100 °C, respectively), with relatively limited dispersion across samples. This suggests that a single representative power value can reasonably characterize each target setting under the experimental conditions investigated. The remaining variability may reflect differences in tissue properties and sample-to-sample experimental conditions.

Validation demonstrated the predictive capability of the calibrated model for 15-min simulations (Fig. 3 and Suppl. Fig. 5 and 6). The validation error was close to the calibration error, with a difference of less than 1 °C, despite the 50% longer ablation duration. This result supports the transferability of the calibrated power beyond the conditions used for parameter fitting and, importantly, suggests that the calibration captures a reproducible relationship between the applicator, generator, and tissue under the tested conditions. However, prediction accuracy varied across temperature settings, with larger discrepancies observed at higher target temperatures. Two factors are likely to contribute. First, at these settings, temperatures near the probe exceed the model’s validity range, with tissue properties entering a nonlinear regime. Second, MR thermometry itself becomes less reliable at elevated temperatures. With a fixed repetition time (TR), temperature-dependent changes in tissue relaxation times alter the magnetization and can cause local signal loss during MWA^66^, which reduces the precision of the temperature measurement. The larger residual errors at high target temperatures therefore likely reflect both model limitations and a degraded reference measurement.

The importance of accurately representing the device is further demonstrated by the effect of incorporating the generator’s feedback-control mechanism. Accounting for the control logic improved agreement with the experimental data at all target temperatures, with greater improvements observed for longer ablations and higher target temperatures. At 60 °C, the local MAE decreased from 3.35 to 1.98 °C (41% reduction), while at 100 °C it decreased from 8.80 to 1.80 °C (80% reduction). This finding has broader implications for the interpretation and validation of thermal ablation models. When experimental data are acquired using generators with proprietary or device-specific feedback mechanisms, failure to reproduce the corresponding control logic may result in variations in delivered power being incorrectly attributed to tissue thermal behavior. This distinction is particularly important because feedback-induced changes in power and temperature-dependent tissue alterations can produce similar temperature signatures. Above 100 °C, dehydration and vaporization progressively modify tissue properties and can alter the rate of energy deposition and temperature rise near the antenna. Consequently, when the delivered power history is unavailable, the ability to uniquely attribute observed temperature changes to temperature-dependent tissue properties may be compromised. Therefore, accurate representation of devices generating and regulating the thermal source should be established as a prerequisite for model validation, and can be a major determinant of predictive accuracy.

Spatially, the largest deviations occurred in voxels close to the ablation probe (Fig. 2–3). Two factors likely contribute. First, MR thermometry is least reliable in the immediate vicinity of the antenna, where susceptibility and signal-void artifacts degrade the temperature measurement. Second, the highly non-linear heating associated with irreversible tissue changes, such as dehydration and carbonization, occurs predominantly near the probe, and these non-linearities were not included in the simulations. However, this region lies well within the coagulation zone, where both simulation and measurement place the tissue above the cytotoxic threshold. These local deviations are therefore unlikely to substantially alter the predicted extent of necrosis. Further residuals co-localized with tissue heterogeneities. *Ex vivo* liver is highly heterogeneous, as shown in the magnitude images (Suppl. Fig. 7). Residual gas in vessels can cause susceptibility artifacts that extend beyond the gas-filled voxels, thereby introducing outliers in the voxel-wise comparison. Although voxels with low SNR were removed during quality-control preprocessing, spatially extended effects may persist in neighboring voxels. These residuals are therefore likely to reflect, at least in part, locally perturbed MR thermometry rather than model error alone. They are nonetheless compounded by the axisymmetric formulation itself, which assumes homogeneous tissue properties and contains no discrete vasculature.

Consistent with these assumptions, agreement was best in relatively homogeneous parenchyma away from both the applicator and macroscopic vascular structures. The local MAE in these regions was accordingly lower than the corresponding global metrics, reaching 1.91 °C and 2.94 °C for the representative calibration and validation cases respectively.

Two additional factors contributed to the residual mismatch. First, the limited spatial resolution of MRI and the geometric distortions inherent to EPI acquisitions (see *Limitations of MR Thermometry Measurements*) can introduce apparent spatial discrepancies even when the underlying temperature distributions are similar. Second, differences in acquisition conditions produced variability in SNR between protocols: as illustrated in Figures 2-3, the 5-min acquisition exhibited higher noise levels than the 15-min acquisition, providing an additional source of variability in the measurements.

Several thermal models have previously been characterized using MR thermometry, but they rely on measurements with limited spatial coverage (one to three slices) and were developped using smaller datasets: For microwave ablation (MWA), Faridi ^48^ and Alpers^49^ each reported 13 ablations. For laser ablation, Fahrenholtz ^67^ reported 20 ablations, and Hübner ^68^ reported 4 ablations. To our knowledge, the present work is the first to validate a thermal model on 24 *ex vivo* ablations with this many measurement points (∼100k–500k informative voxels after masking) using a volumetric approach.

### *In vivo* study

For the *in vivo* cohort, a spatially uniform blood perfusion term was added to the model and calibrated jointly with input power on three representative cases. The resulting perfusion rate was then applied unchanged to all 30 cases, regardless of ablation location within the liver. Registration was successful across the cohort despite frequent folding and motion artifacts. Overall, good qualitative agreement of simulated temperature maps with the experimental measurements was observed (Fig. 4-5). The cohort-wide mean absolute error (MAE) was 2.93 ± 0.70 °C (mean ± SD), with largest deviations concentrated near the antenna, and in perivascular regions (Fig. 3). Indeed, close to the vessels a uniform perfusion term cannot capture convective heat-sink effects. Moreover, *in vivo* measurements are inherently less stable than their *ex vivo* counterparts, as physiological motion, perfusion induced signal fluctuations, and reduced baseline stability introduce sources of variability and artifacts. The present dataset was also affected by boiling-induced susceptibility artifacts. Because the developed quality-control criteria were defined on global signal characteristics: signal-to-noise ratio and temporal coherence, with arbitrarily defined thresholds, it failed to identify more complex artifact signatures. These are either temporal (abrupt, transient negative drops in apparent temperature, most plausibly boiling-induced) or spatial (localized signal drift) confounding events. Supplementary Figure 8 illustrates representative examples of corrupted voxels, which introduce outliers into the model-measurement comparison. As a result, the pooled voxel-wise error distribution was markedly right-skewed, with the upper tail dominated by a subset of heavily corrupted voxels. In this respect, the simulations may also provide valuable insights into artifacts affecting MR thermometry measurements, opening new perspectives for their characterization and interpretation. Indeed, Horstmann et al. and Nouwens et al. demonstrated that MWA simulations can be used to detect and characterize boiling-induced or air motion-induced susceptibility artifacts, effectively separating the artifact-related contribution from the underlying thermal signal^69,70^. This highlights a complementary role for thermal simulations beyond temperature prediction.

Despite these confounders, agreement in relatively unperturbed tissue remained consistent across cases. In three cases examined in detail (Fig. 3 and 5, Suppl. Fig. 8), per-voxel TAAE within ROIs placed outside perivascular regions ranged from 0.98 to 5.50 °C, 1.33 to 6.26 °C, and 1.45 to 5.65 °C, with ROI means of 2.34, 2.40, and 2.36 °C respectively, values comparable across cases and below the cohort-wide MAE of 2.93 ± 0.70 °C. In each case the upper extreme corresponded to a single voxel showing visible temporal drift.

Following the volumetric characterization of the thermal field, necrosis prediction was investigated using thermal dosimetry. Simulation-derived lesions were compared with reference segmentations obtained from post-ablation T1-weighted imaging, using the Dice similarity coefficient and sensitivity, and an equivalent analysis was performed for lesions derived from MR-thermometry-based dosimetry. Such comparisons are rarely performed volumetrically, most studies relying on 2D slice-based evaluation, and only a limited number of volumetric assessments of lesion prediction have been reported to date^27,30,49^. The physics-based model predicted the ablation zone more accurately than MR thermometry dosimetry on both metrics, with a median Dice of 0.78 [0.69-0.80] versus 0.61 [0.58-0.69] and a sensitivity of 0.83 [0.78-0.89] versus 0.74 [0.60-0.83]. Both paired differences favored the simulation and were statistically significant (Wilcoxon signed-rank test, p = 2.6 × 10^−6^), with Hodges–Lehmann median paired differences of +0.12 (95 % CI +0.09 to +0.15) for Dice and +0.12 (95 % CI +0.06 to +0.17) for sensitivity. The best case reached a Dice of 0.85.

This result is consistent with the limitations of MR thermometry dosimetry. Thermal-dose thresholding transfers voxel-wise thermometry noise and artifacts directly into the lesion boundary, and does so nonlinearly: because CEM43 depends exponentially on temperature, artifacts degrade the resulting dose estimate more severely than they degrade the temperature measurement from which it is computed. Whereas, simulation-based framework offers an inherent advantage: It yields noise-free dose estimates at a resolution independent of the acquisition. Indeed simulated CEM43 maps computed at 1 mm^3^ are less affected by partial-volume effects than experimentally derived maps at 2.3 × 2.3 × 3.0 mm^3^, particularly along the slice direction where the acquired voxel is largest. Although the simulated lesions achieved good overall coverage of the thermal damage, some errors persist, most notably an overestimation of the ablation zone along the antenna shaft. This may reflect an inaccuracy in the modelled axial power deposition or tissue remodeling following the ablation, and the present data do not allow the separation of these two contributions. However, its consequences for treatment planning are limited, since the target region is normally positioned near the antenna tip, and the affected voxels therefore lie outside the region in which the ablation margin is assessed. At the level of whole-lesion volume, simulated and reference volumes were strongly correlated (Pearson r = 0.986; Lin’s CCC = 0.985) with a small mean bias of −20 mm^3^. The limits of agreement (−314 to +273 mm^3^) were nevertheless wide relative to this bias, indicating that a small number of cases depart substantially from the reference despite good cohort-level agreement. These cases are illustrated in Supplementary Figure 9: fragmented or distorted lesions attributable to mechanical deformation following needle removal, and partially overlapping ablation zones.

Explicitly modelling segmented vasculature substantially improved perivascular temperature prediction, reducing the MAE by 34% (from 5.47 to 3.63 °C) and 59% (from 5.39 to 2.22 °C) across the two datasets. Time-averaged error maps confirm this improvement is localized to voxels adjacent to segmented vessels, and temporal profiles show the 3D two-compartment model captures the localized heating reduction that the axisymmetric formulation cannot represent. This local gain did not translate into improved global overlap: the Dice coefficient was unchanged. Indeed, the perivascular voxels in which the two models differ represent only a small fraction of the voxels entering the Dice computation, so a substantial local improvement in predicted temperature translates into only a marginal change in a global overlap metric. The Dice is therefore poorly suited to detecting the clinically relevant errors, such as small regions of incomplete ablation adjacent to blood vessels, which are a recognized cause of local recurrence.

### Optimization-related limitations

Parameter calibration was performed using an exhaustive grid search, with parameter bounds based on literature values^54^ and nominal generator settings, and grid resolution matched to the temperature precision of the MR thermometry data. However, sensitivity analysis showed that input power and perfusion are not jointly identifiable from thermometry alone: a compensation valley in the cost landscape allowed a range of parameter pairs to reproduce the measurements within experimental uncertainty. The calibrated values should therefore be interpreted as effective model parameters rather than direct physical estimates. Furthermore, because MAE was used as the sole loss function, clinically relevant outcomes such as lesion volume and boundary accuracy were not explicitly optimized. Multi-objective formulations that balance temperature agreement with geometric criteria could therefore provide a natural extension of this work^71,72^. Despite these limitations, predictive performance remained robust against parameter uncertainty, with predicted ablation volumes achieving a median Dice score of 0.78 (maximum 0.85), even though geometric agreement was not included in the calibration objective.

### Limitations with lesion comparison

Several factors may contribute to the mismatch between the simulated and reference lesions, arising both from limitations of the reference standard and from simplifications in the modeling framework. First, the reference lesions were segmented from post-ablation T1-weighted images depicting resulting perfusion deficit rather than coagulative necrosis itself, that would require histopathological assessment. In the acute post-ablation setting, the boundary of this non-perfused volume is inherently uncertain. The peripheral transition zone contains a mixture of irreversibly damaged and still-viable cells whose fate evolves over the hours to days following ablation, while the surrounding hyperemic and edematous rim blurs delineation^73,74^. Image quality and spatial resolution further limit how precisely this boundary can be segmented. Imaging-based lesion segmentation should therefore be considered a radiological surrogate rather than a direct biological ground truth. Nevertheless, post-ablation T1-weighted imaging is routinely used in clinical practice to assess ablation extent. The present comparison thus reflects the reference criterion against which a predictive model would ultimately be evaluated in a clinical setting. A second source of uncertainty is related to tissue deformation between the pre- and post-ablation imaging configurations. Following probe removal, lesions may get distorted, deformed, or fragmented, potentially as a consequence of tissue remodeling, respiratory motion, inter-lobar deformation, and mechanical disruption associated with needle withdrawal. Together, these effects introduce uncertainty into the spatial correspondence between the simulated lesions and the reference ablation zones. Accurate quantitative comparison therefore should rely on precise registration between the pre- and post-ablation configurations, for which residual non-rigid deformation remains an important source of error.

On the modeling side, the primary lesion comparison relied on a generic reference domain rather than patient-specific anatomy. Consequently, effects associated with the true liver geometry, as well as local heat-sink effects from individual vessels, were not explicitly represented. In the complementary two-compartment simulations, however explicit modeling of the vasculature did not translate into a substantial increase in Dice overlap. At the whole-lesion scale, ablation extent therefore appears to be governed primarily by the antenna power deposition and the effective parenchymal perfusion rate, whereas explicit vessel modelling mainly refines perivascular margins. Finally, heating-induced tissue contraction was not incorporated into the simulations. Thermal contraction can alter both the geometry and apparent extent of the resulting lesion and may therefore contribute to discrepancies in lesion shape^75–77^.

### Limitations with MR thermometry measurements

Although MR thermometry enables non-invasive, real time *in vivo* monitoring of the 3D temperature field during ablation, with typical spatial resolution of 2-3 mm, temporal resolution of 4 s, and volumetric coverage of the entire ablation zone, it is not yet widely used for numerical model validation and remains subject to several limitations (either intrinsic or specific to this study):

- Partial volume effect (intrinsic): MRI encode information on a discrete voxel grid. The measured MR signal is spatio-temporally averaged over each voxel volume, and the acquisition frame duration, which can blur sharp temperature gradients and reduce apparent peak temperatures.
- The second is sequence-related. EPI-based sequences introduce geometric distortions in the phase-encoding direction ^78^. Such artifacts were not corrected in the considered thermal maps, thus may introduce additional spatial errors and cause misalignment of simulated temperature maps over the MR thermometry-derived maps.
- Another sequence-related limitation concerns the k-space sampling. As previously reported ^30^, the acquisition strategy of the commercial segmented GRE EPI sequence is not well suited to moving organs: within a single shot, it fills k-space using interleaved lines from different slices rather than sampling one slice at a time. As a result, each reconstructed slice can combine data acquired at slightly different time points, increasing sensitivity to motion and leading to reduced SNR, more pronounced folding artifacts, and temporal signal averaging.
- The slice gap was not accounted for in the processing pipeline when averaging simulated temperatures onto the MR voxel grid. As a result, the through-plane averaging performed during simulated field resampling, implicitly included the inter-slice gap, whereas MR thermometry samples signal only within the acquired slice volume. This mismatch in the effective sampling volume introduces residual temperature errors.
- MRI thermometry can be compromised by boiling-induced susceptibility artifacts^28^. These artifacts cause large temperature measurement errors that prevent accurate lesion size prediction^29,30^. Bubble-induced artifact formation typically produces dipole like positive and negative temperature offsets. Correction is possible when a robust prior to the expected temperature evolution is available. In particular Dantas et al. showed that the boiling-induced susceptibility artifact contribution can be isolated and removed from the corrupted temperature maps under the assumption that the true temperature field and the artifact remain locally stable over time^30^. An alternative approach has been proposed in the context of mild hyperthermia by Nouwens et al.^79^, using a model-based temperature estimation. Building on these approaches, the simulations developed in the present study could provide a physically grounded prior to temperature increase during microwave ablation, enabling more accurate estimation of the susceptibility artifact contribution at each time point as recently shown by Horsmann et al^69^.

### Limitations with modeling

The model-related limitations are presented in decreasing order of impact. Uncertainty in the antenna design is expected to dominate, followed by uncertainty in perfusion, then dielectric properties and finally thermal properties. ^80,81,55,82–84,56^

- **Importance of correct MWA antenna design**: In our view, accurate knowledge of the antenna geometry and electromagnetic design is the most critical requirement to reliably simulate the temperature field. The literature reports a wide range of antenna architectures, from basic designs (monopole, dipole and slot antennas) to more advanced configurations aimed at improving power coupling, limiting invasiveness and reducing backward heating along the shaft (via chokes or sleeves) to achieve more regular ablation zones. Each antenna design is associated with a unique heating pattern^8,85,86^. Therefore, accurate prediction of the resulting ablation shape requires a detailed understanding of the antenna’s geometrical and physical characteristics. Knowledge of the device’s operating principles is also critical. Indeed, experimental data showed that temperature-feedback control strongly influenced the thermal field compared with constant power delivery.
- **Limitations due to the absence of the heat sink effect:** The importance of vascular perfusion for accurate lesion prediction has been underlined in many studies, either *ex vivo*^14,87^ or *in vivo*^44^. Our observations from *in vivo* experiments are consistent with the literature. Figure 8 showcases a gradual decrease in local energy deposition in the vicinity of a large blood vessel near the applicator. This leads to a localized mismatch visible in the residual maps, reaching up to 15 °C, and in the corresponding temporal temperature profiles (Suppl. Fig. 11). A reduced lesion extent adjacent to the vessel is also apparent on post-ablation T1-weighted images (Suppl. Fig. 12). This limitation has been addressed in two cases with the use of subject-specific liver geometry with explicit vessel segmentation and incorporation of a 3D vascular cooling model. As a first approximation, this model was based on a modified Pennes bioheat equation, in which the domain was divided into two compartments, each with its own perfusion term. However, explicitly modeling blood flow with computational fluid dynamics (CFD) would more accurately capture the heat sink effect of large vessels ^88–90^.
- **Limitation due to tissue modeling approximation**: In the current computational model, liver tissue was assumed to be homogeneous, with constant dielectric and thermal properties. As a result, neither spatial heterogeneity nor the temperature dependence of tissue parameters was represented. For a more realistic tissue modeling, liver composition could be characterized using quantitative MRI biomarkers such as proton-density fat fraction ^91^ and integrated into the simulation^92,93^. For clinical translation, it would be important to account for dielectric property variability between normal and pathological liver tissue ^94^. Additionally, fat layer presence has been reported to modify the heat source distribution^95,96^. Lastly, as previously mentioned, high ablation temperatures can induce irreversible structural alteration at cellular and molecular level, leading to nonlinear changes in both dielectric and thermal properties^55,56,58^. Those effects were not modeled in the simulations. Despite these simplifications, the use of (zeroth-order) constant parameters appeared sufficient to reproduce the 3D thermal field within the temperature range investigated in this study. Such strategy has previously been demonstrated in reference studies undergoing HIFU-induced hyperthermia, in the 2000s ^97–99^.

All in all, we believe that having volumetric thermal measurements from MR thermometry is a significant advantage. Numerous ablation models have been proposed for radiofrequency (RF) energy^90,100,101^ or MW energy^43,44^. However, in the absence of *in vivo* 3D thermal measurements, these models are typically validated indirectly using post-ablation lesion imaging. Lesion-based validation, combines errors in the thermal model with uncertainties in the damage threshold, lesion segmentation, and post-procedural tissue changes, making it difficult to identify the source of disagreement.

In contrast, the proposed model was characterized based on a physical quantity: temperature. This enables more mechanistic interpretation of residual errors, since the temperature field is governed by heat-transfer-physics. This provides the means to iteratively refine the model, first by adjusting the source term (power deposition) and subsequently the perfusion term, to obtain a simplified yet representative description of the thermal field generated by the device.

## Conclusion

We performed 3D validation of a microwave ablation model on 24 *ex vivo* and 39 *in vivo* datasets acquired on a preclinical platform using volumetric MR thermometry, corresponding to a total of 15 million informative measurement points. Despite model simplifications, the simulated and measured temperature evolutions showed visually satisfactory spatial and temporal agreement. Lesion prediction achieved a median Dice score of 0.78 and maximum Dice score of 0.85. A detailed description of the vessel architecture combined with 3D modelling improve the temperature accuracy at the vicinity of the vessel.

## Acknowledgments

This work received financial support from the French National Investments: ANR-24-CE92-0073 (SMART-HEAT project) and the CNRS through the MITI interdisciplinary programs under its exploratory research program (CHAUPATAT project).

## Notes

**Conflict of interest statement** Valéry Ozenne and Bruno Quesson are co-funders and shareholders of Certis Therapeutics. Pierre Bour and Thibaut Faller are employees of Certis Therapeutics

### Competing Interest Statement

Valéry Ozenne and Bruno Quesson are co-funders and shareholders of Certis Therapeutics. Pierre Bour and Thibaut Faller are employees of Certis Therapeutics

