## Supplementary material for "Magnetic Resonance Thermometry-based validation of liver tumor microwave ablation computational modeling"

### Supplementary information

#### Assessment of vessel-mediated cooling

The 2D axisymmetric model presented in the main article assumes a homogeneous tissue environment and does not represent convective cooling by large vessels. To assess the magnitude of this limitation, a complementary 3D pipeline was developed and applied to two *in vivo* cases in which the ablation was performed close to a large vessel. The aim was threefold: to quantify the perivascular error incurred by neglecting vascular cooling, to test whether a simple two-compartment extension of the Pennes model recovers it, and to demonstrate the feasibility of validating such a model against MR thermometry. This analysis is exploratory and based on two cases.

**Vascular segmentation and mesh generation.** Vessels were semi-automatically segmented from the pre-interventional T1-weighted acquisition obtained immediately after needle placement, converted to surface meshes, imported into COMSOL and combined with the device geometry. Supplementary Figure 10 shows the successive steps of mesh generation and device placement.

**Two-compartment thermal model.** The computational domain is treated as a two-compartment medium, partitioned into parenchyma and vessel lumen, each assigned its own dielectric and thermal properties (Supplementary Table 2). Parenchymal properties are unchanged from the 2D axisymmetric study (Table 1). The vascular heat sink is represented by an elevated perfusion rate assigned to the lumen compartment, following the modified-Pennes formulation used for large-vessel cooling by Vaidya et al. and Frackowiak et al [1,2]. This approach was chosen for its simplicity and because it avoids solving the flow field; the perfusion term in the lumen is a numerical surrogate for convective washout rather than a physiological perfusion rate.

**Selection of the vessel-compartment perfusion rate.** Two limiting cases were considered. An isothermal (Dirichlet) condition at $T\_b$ on the tissue-vessel interface over-predicted the cooling, while perfusion rates reported for the vessel compartment in the literature ($0.05–0.1\ s^{-1}$ ) under-predicted it. An intermediate value of $\omega = 0.3\ s^{-1}$ was therefore selected manually by comparison with the measured temperature fields, corresponding to a factor of 20 above the parenchymal rate of $0.015\ s^{-1}$. This single value was applied unchanged to both datasets, and no other model parameter was modified from the 2D study.

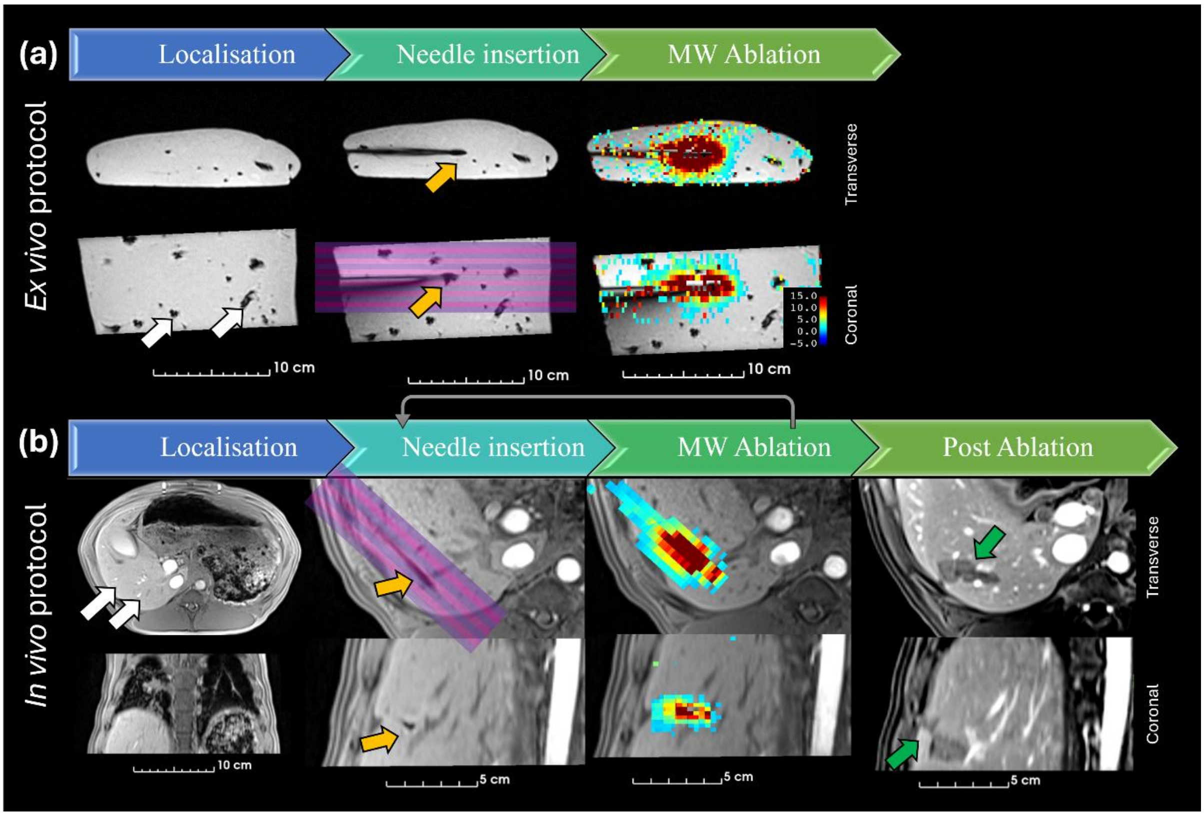


**Supplementary Figure 1.** Schematic representation of the experimental protocol for MR-guided microwave ablation in the *ex vivo* (a) and *in vivo* (b) configurations. In both cases, an anatomical T1-weighted acquisition is first performed to plan the device trajectory, localize the target region, and identify surrounding anatomical structures such as adjacent vessels (white arrows). After insertion, a second anatomical acquisition confirms the antenna position (yellow arrow) and is used to center the MR thermometry slices (pink and purple stripes). Ablation is then monitored in real time with a multi-slice MR thermometry sequence, and the resulting temperature maps are overlaid on the post-insertion anatomical images. In the *in vivo* case, contrast-enhanced T1-weighted imaging is acquired after ablation to delineate the ablated region (green arrow).

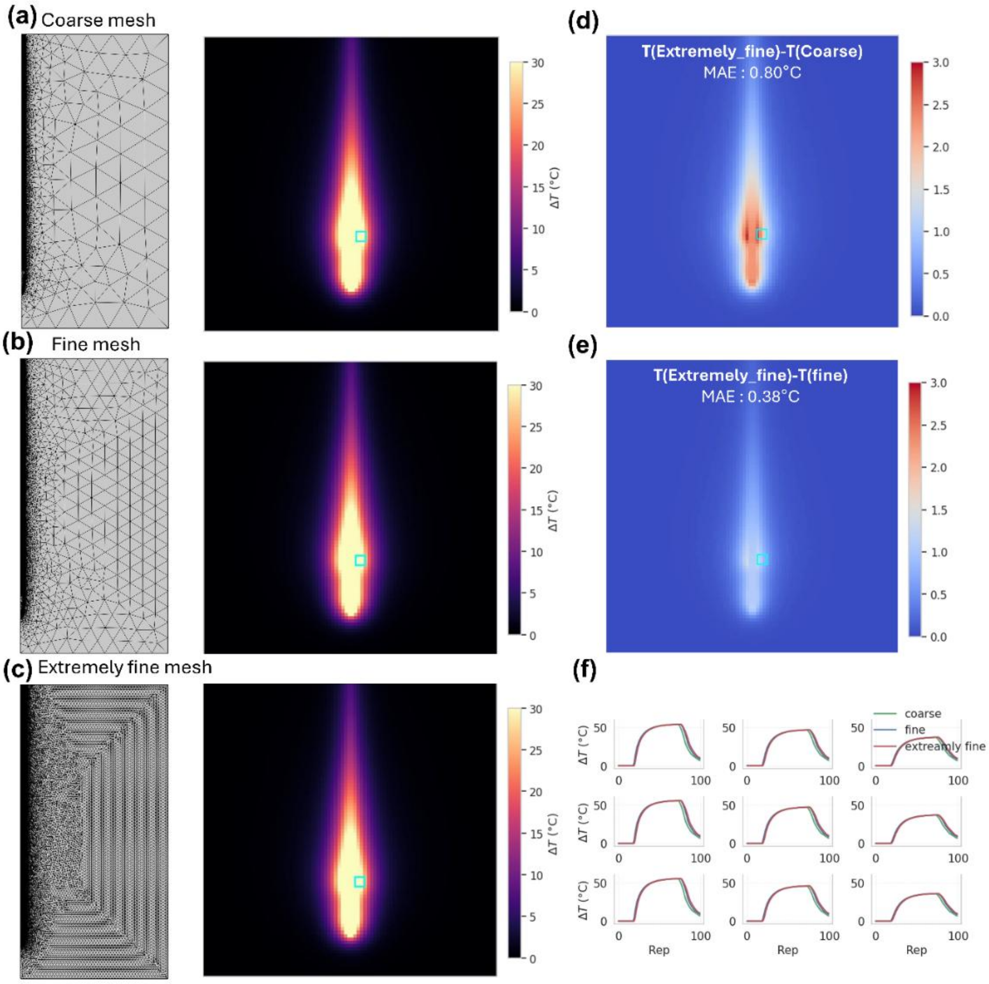



**Supplementary Figure 2. Mesh convergence analysis.** (a–c) Computational mesh (left) and corresponding temperature-rise field $\Delta T$ (right) for the coarse (a), fine (b) and extremely fine (c) discretization of the axisymmetric domain (element counts and size ranges in the Table below). Fields are shown at repetition #45. The cyan square outlines the region of interest ($3 \times 3$ voxels at 1 $mm^3$ resolution) used for plotting the temporal temperature evolution in (f). (d, e) Voxel-wise time averaged absolute difference between the extremely fine solution and the coarse (d) and fine (e). The whole-field mean absolute error (MAE) is 0.80 °C for the coarse mesh and 0.38 °C for the fine mesh; discrepancies are concentrated in the high-gradient core and remain below 0.4 °C elsewhere. (f) $\Delta T$ time courses over the 100 repetitions for the three meshes, one panel per voxel of the region of interest outlined in (a–c). The coarse solution deviates from the two finer ones mainly during the cooling phase, whereas the fine and extremely fine solutions are visually indistinguishable. Refining beyond the fine mesh changes the predicted temperature by less than 0.4 °C, i.e. below 1% of the peak temperature rise (≈50 °C) and well below the experimental uncertainty of MR thermometry; the fine mesh was therefore used for all simulations reported in the main text.

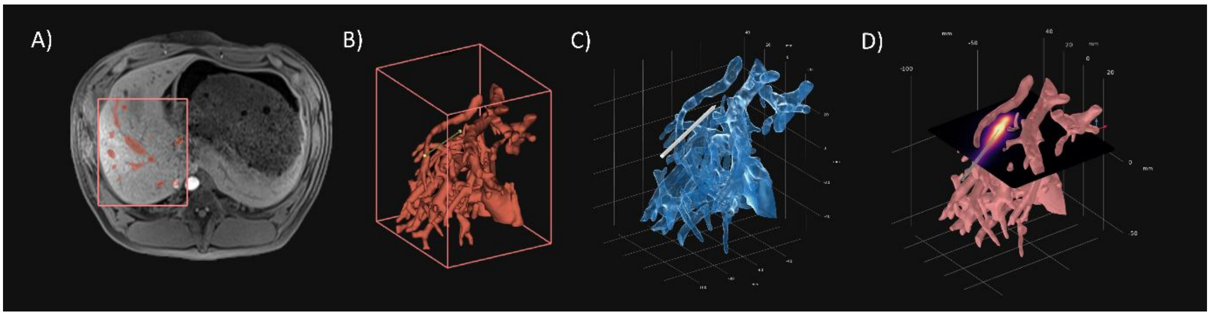


**Supplementary Figure 3: Pipeline for 3D multi-compartment anatomical modeling.**

The pre-ablation T1-weighted images were used to segment the relevant anatomy and to extract the needle tip and insertion point coordinates. The volume was cropped around the ablation antenna, and vessels were semi-automatically segmented within this region of interest. The vessel segmentation was then imported into COMSOL Multiphysics and meshed, with the antenna positioned to match the pre-ablation imaging. In the simulations, blood vessels and liver parenchyma were treated as two separate compartments, each with its own biophysical properties.

(A) Axial view of the pre-procedural T1-weighted image, with the ROI box and vessel segmentation inside it. (B) 3D rendering of the ROI and vessel segmentation (red) together with the needle trajectory (yellow), in 3D Slicer. (C) Vasculature and antenna geometry in COMSOL after meshing. (D) Simulation output showing the computational geometry and the spatial temperature profile in a slice positioned along the ablation probe.

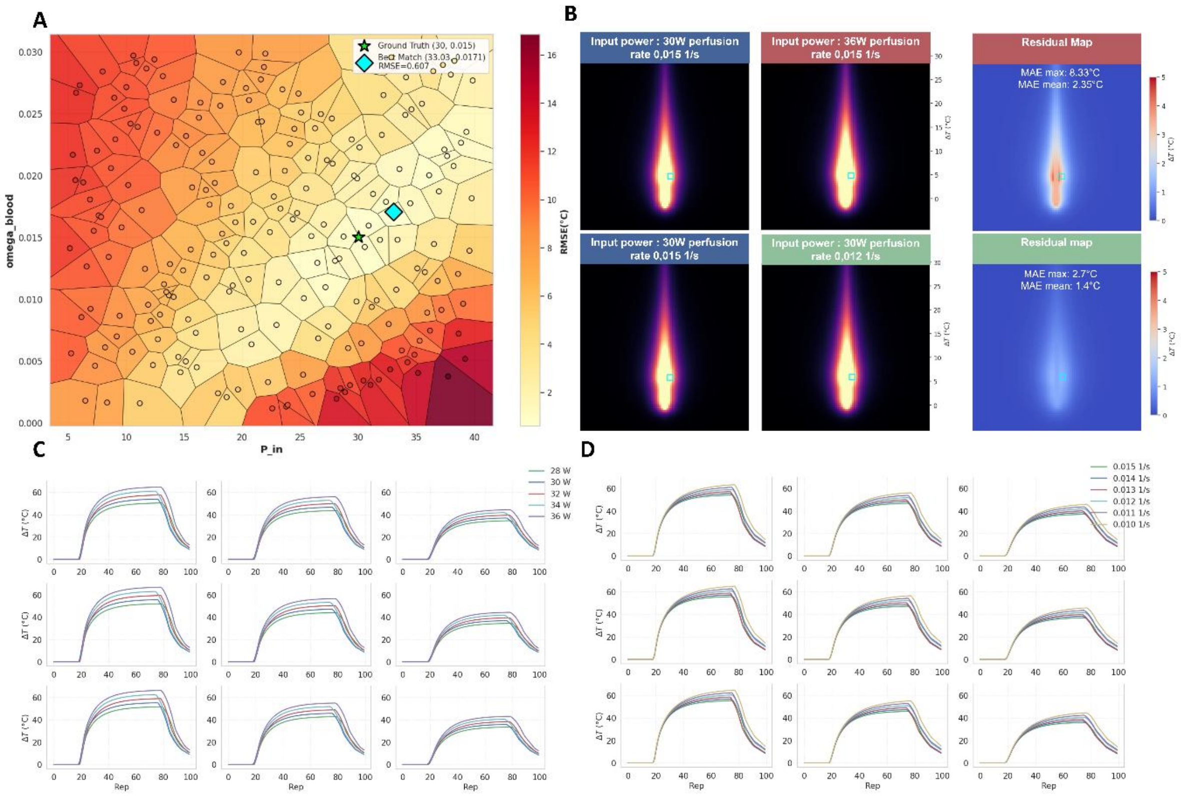



**Supplementary Figure 4: Sensitivity and identifiability analysis of the joint power-perfusion calibration.**

**(A)** RMSE landscape as a function of the model parameters (P_in: input power (W); ω_blood: blood perfusion rate ($s^{-1}$)). The surface is reconstructed by Voronoi tessellation of the sampled parameter sets (dots), generated by Latin hypercube sampling over a constrained parameter space. Ground-truth parameters are indicated by a green star (30 W, 0.015 $s^{-1}$) and the minimum-RMSE sample by a cyan diamond (33.03 W, 0.0171 $s^{-1}$; RMSE = 0.607 °C). A low-error valley runs diagonally from bottom-left to top-right and represents a compensation ridge: raising the power and raising the perfusion cancel each other out thermally, since greater energy deposition is offset by greater convective washout, so many parameter pairs reproduce nearly the same temperature history. The problem is therefore poorly identifiable, and a displacement of 10% in power and 14% in perfusion from ground truth still yields a sub-degree RMSE.

**(B)** Simulated temperature maps (single slice, 1 $mm^3$ voxels, at rep 45) for the reference case and two perturbations of equal relative magnitude (±20%). Top: input power perturbation (30 → 36 W). Bottom: perfusion perturbation (0.015 → 0.012 $s^{-1}$). Right column: time-averaged absolute difference relative to the reference. The power perturbation produces a substantially larger deviation (max MAE 8.33 °C, mean 2.35 °C) than the perfusion perturbation (max MAE 2.7 °C, mean 1.4 °C), and the two produce distinct spatial patterns, with the power residual concentrated along the whole heating track and the perfusion residual weaker and more diffuse.

**(C)** Temperature-time curves within a 3×3 region of interest centred on the applicator, for an input power sweep from 28 to 36 W at fixed perfusion (0.015 $s^{-1}$). The curves separate from the onset of heating, as energy deposition governs the ramp.

**(D)** The same region of interest for a perfusion sweep from 0.010 to 0.015 $s^{-1}$ at fixed power (30 W). In contrast to (C), the curves remain nearly superimposed during the initial ramp and diverge mainly during the plateau and cooling phases.

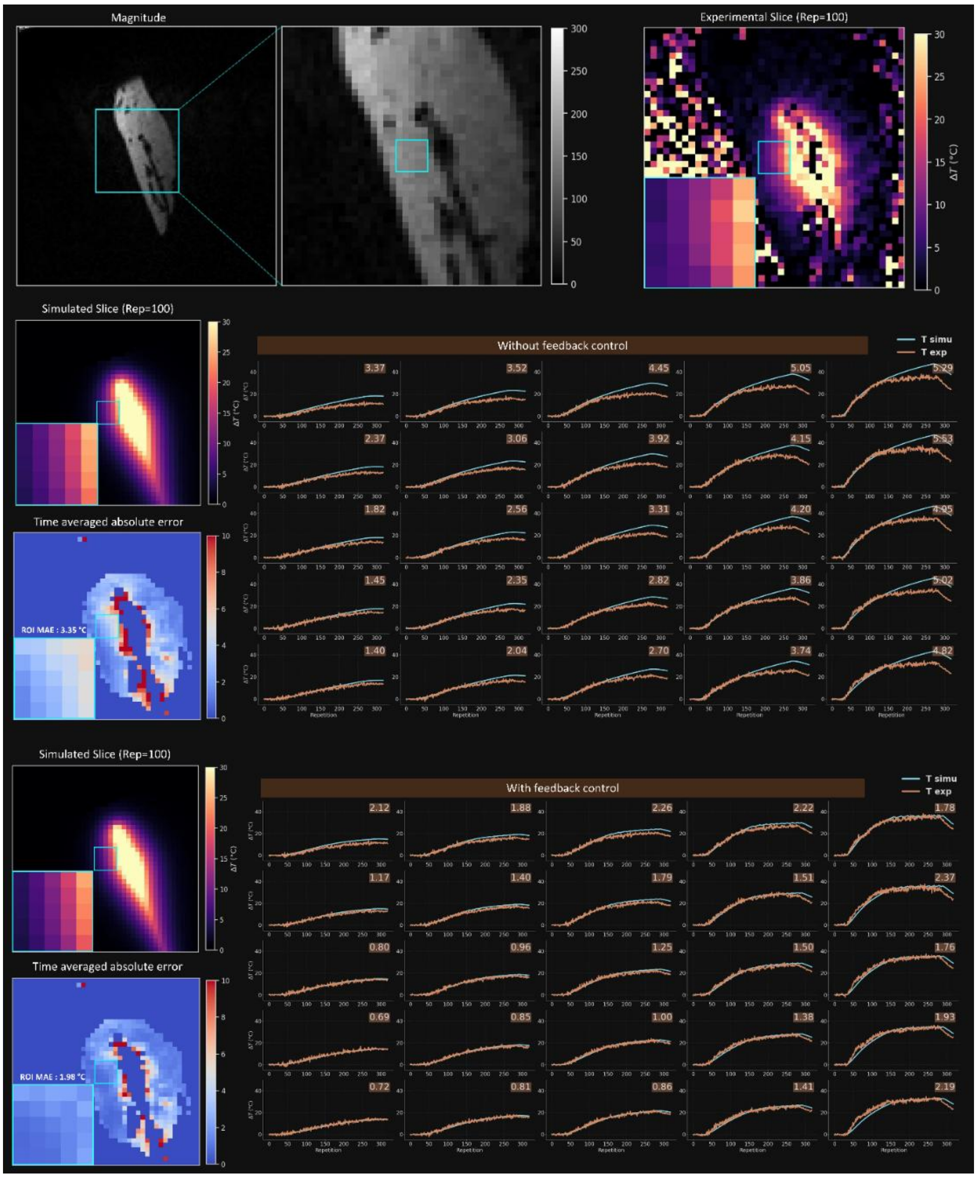


**Supplementary Figure 5: Comparison of simulated and experimental temperature dynamics during *ex vivo* MWA at 60 °C, with and without temperature feedback control.** Temperature evolution is shown for a 15-min ablation protocol targeting 60 °C, performed with (middle panel) and without (bottom panel) temperature feedback control. Top panel: magnitude image centered on the ablation probe tip, providing anatomical reference, and the corresponding experimental temperature map at a representative time point. Middle and bottom panels: simulated temperature slice at repetition #100, time-averaged absolute error map, and temporal temperature curves within a 5 × 5 voxel ROI. Each subplot of the 5 × 5 grid corresponds to a single voxel and shows the experimental (orange) and simulated (blue) temperature time courses; the mean absolute error per voxel over the whole acquisition is reported in the top-right corner of each subplot. The ROI is outlined in cyan on each spatial map.

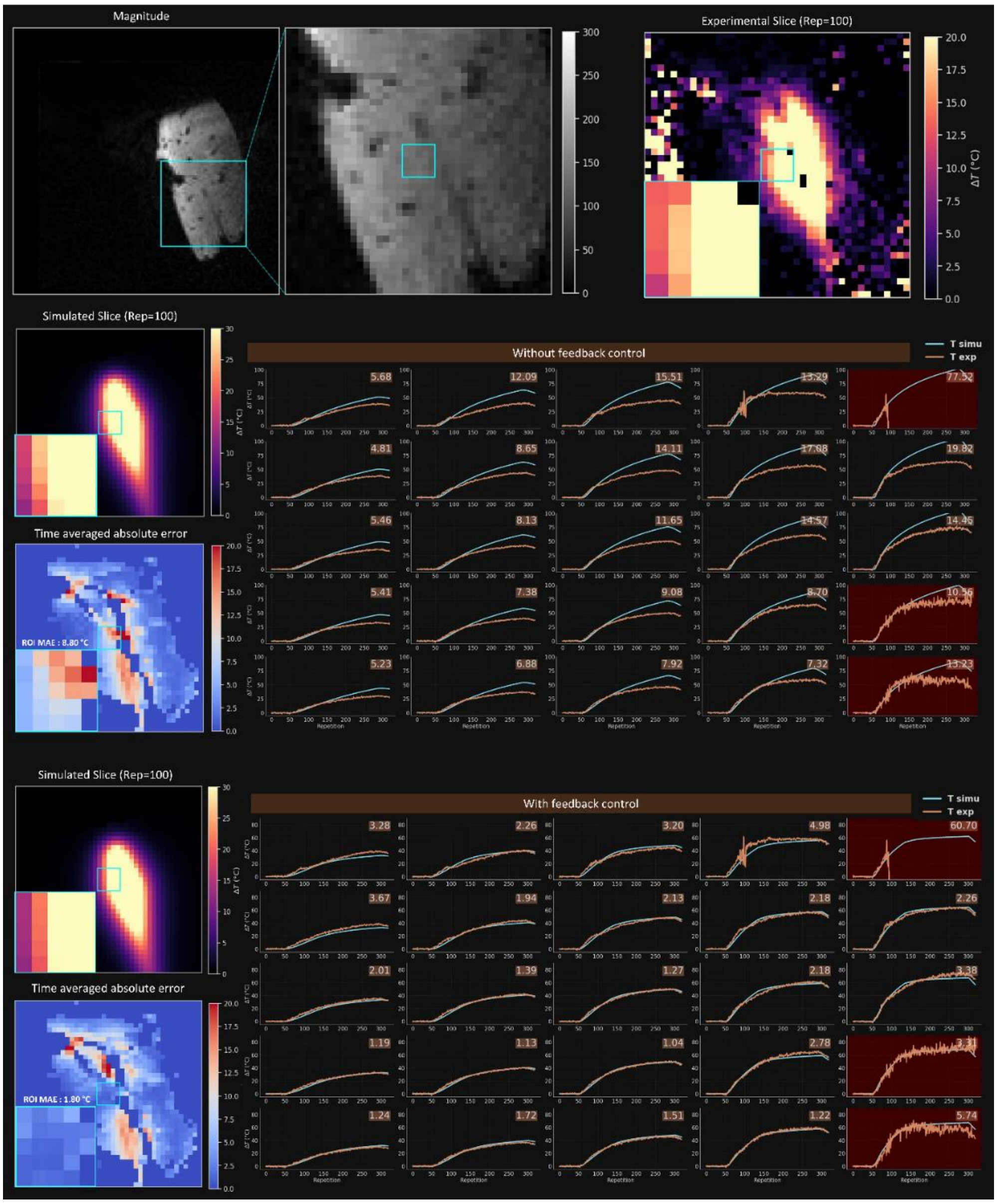


**Supplementary Figure 6**: **Comparison of simulated and experimental temperature dynamics during *ex vivo* MWA at 100 °C.** The legends of supplementary Figure 4 applies.

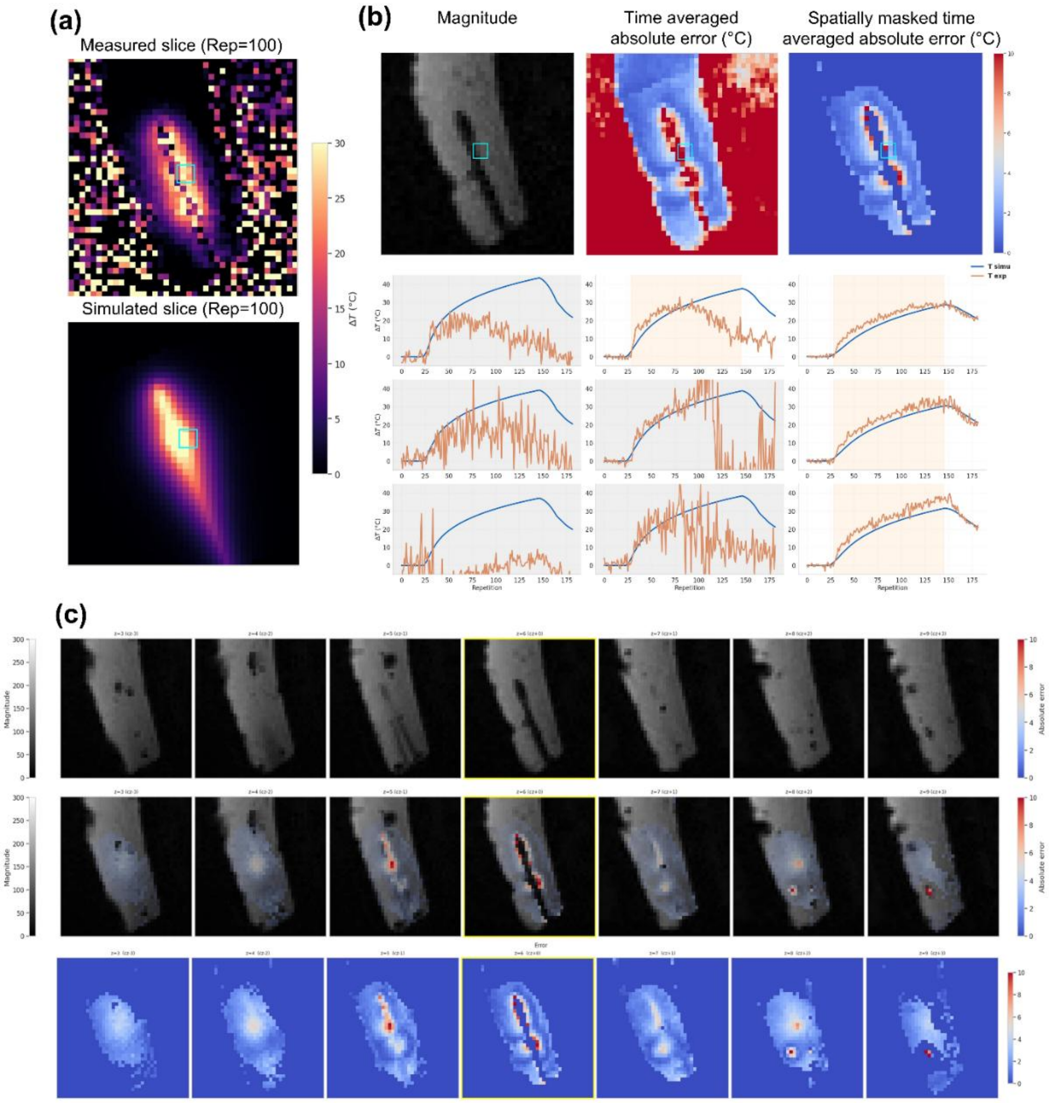


**Supplementary Figure 7: Spatial distribution of the simulation-experiment discrepancy: representative *ex vivo* case. (a)** Experimentally measured temperature slice at a representative time point (top) and the corresponding simulated temperature map (bottom). **(b)** *Top row:* MR thermometry magnitude image, on which the ablation probe and the ex vivo liver sample can be identified (left); time-averaged absolute error between simulated and measured temperature maps before masking (center); and the same error map after the application of the quality-control (QC) mask (right). *Bottom row:* temporal evolution of the simulated (blue) and experimental (orange) temperature increase for each voxel of a $3 \times 3$ ROI, indicated by a cyan box on the spatial temperature and error maps. Subplots are arranged to match the spatial layout of the ROI. Grey-shaded panels mark the voxels discarded by the QC screening, and the orange background spans the heating period. Voxels within the applicator artefact region (left column) show strongly corrupted, non-physical temporal variations, whereas voxels immediately adjacent to them and located in the parenchyma (right column) follow the simulated heating and cooling curves closely. **(c)** *Top row:* magnitude images across seven consecutive slices ($z = cz - 3$ to $cz + 3$; the slice centred on the applicator, cz, is outlined in yellow). Macroscopic vessels are identifiable as small hypointense regions within the parenchyma. *Middle row:* time-averaged absolute error for each slice, overlaid on the corresponding magnitude image. *Bottom row:* time-averaged absolute error maps after masking. Residuals remain spatially concentrated along the applicator and at tissue heterogeneities. These localized error regions can be attributed to corrupted measurements, most likely from susceptibility effects, signal voids, or trapped gas, and/or to the model assumption of tissue homogeneity, which does not resolve discrete vasculature. Agreement is best in homogeneous parenchyma away from both the applicator and these heterogeneities.

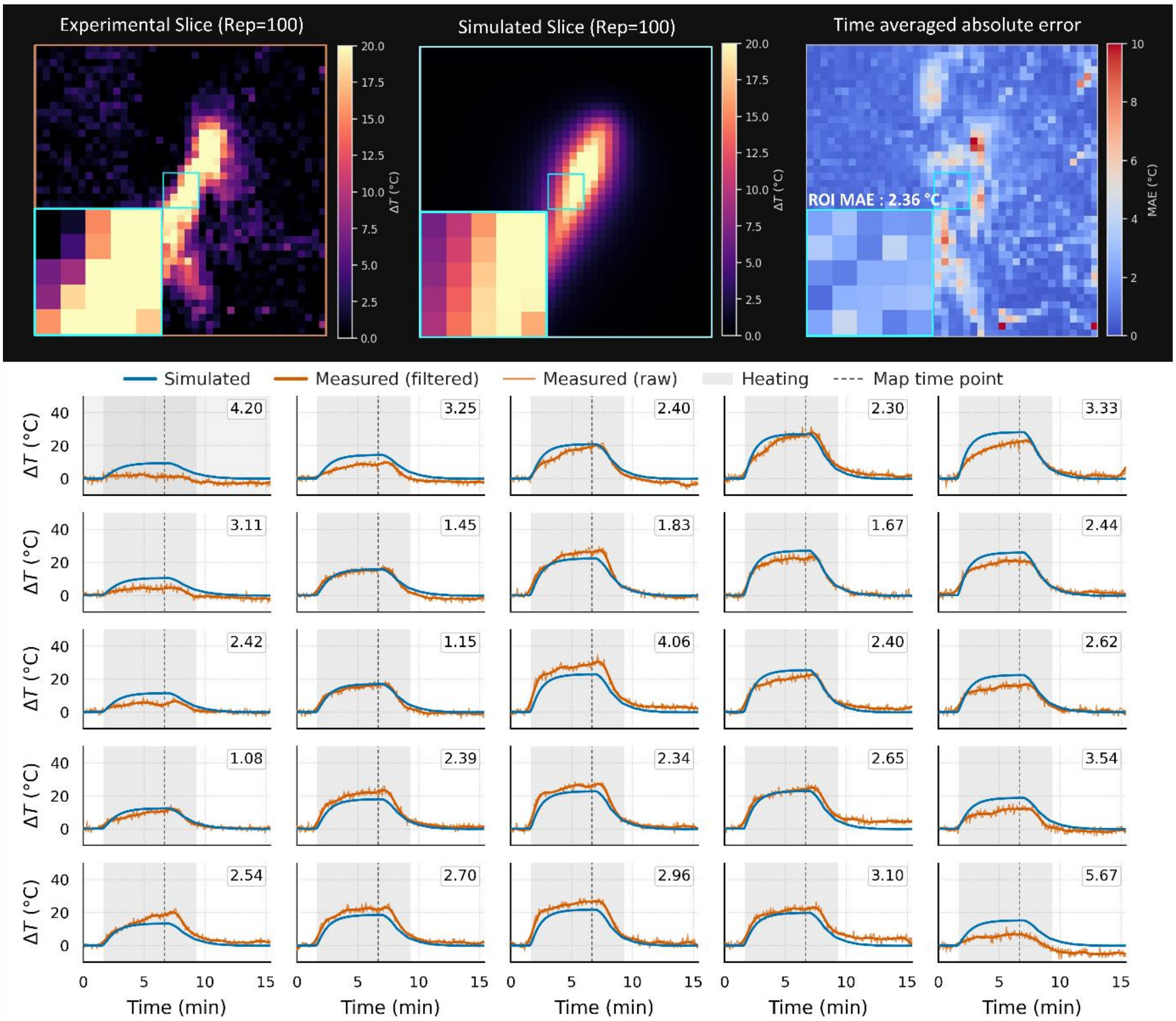


**Supplementary Figure 8: Additional *in vivo* ablation case. (1.5T, Pig 5, abl 2)**

Top row: MR thermometry slice centered on the ablation probe at a representative time point, the corresponding simulated slice, and the time-averaged absolute error map. The 5 × 5 voxel region of interest is outlined in cyan and shown enlarged over each map; the mean absolute error within the ROI is reported on the error map. Bottom row: simulated (blue) and measured (orange) temperature time courses for each voxel of the ROI. Subplots are arranged to match the spatial layout of the ROI, and the MAE (°C) computed over the whole ablation time course is given in the top-right corner of each plot.

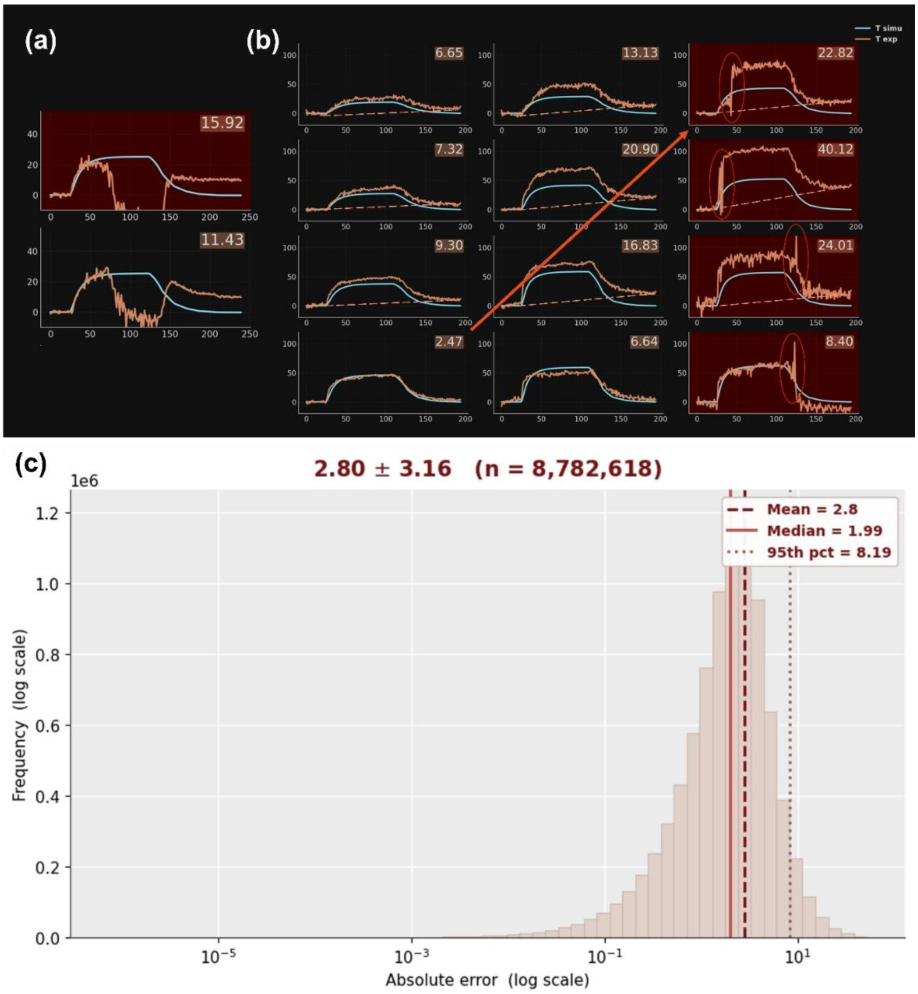


**Supplementary Figure 9: Confounding effects that bypass the quality-control screening**

Representative cases in which MR thermometry measurements are corrupted by effects not captured by the QC criteria, and which therefore inflate the reported error metrics. In (a) and (b), the simulated temperature elevation is shown in blue and the experimental one in orange; the inset value gives the time-averaged absolute error of the voxel (°C). The background shading indicated voxels that were labeled as corrupted by the QC procedure. **(a)** Localised temporal event: Two neighbouring voxels for which simulation and experiment agree well up to approximately the 70th repetition, after which the measured signal is affected by an abrupt disruption producing a large negative drop in the apparent temperature, followed by a persistent offset once the signal recovers. The upper voxel was flagged as unreliable by the QC screening, whereas the lower one was not, despite being affected by the same event. The discrepancy here is confined to a limited time interval and is unrelated to the thermal model. **(b)** Localised spatial event: Simulated and experimental temperature evolution within a ROI of 4 × 3 adjacent voxels of a single thermometry slice, displayed according to their spatial arrangement. The red arrow indicates the direction along which the simulation-experiment agreement degrades. The lower-left voxels show close agreement over the whole heating and cooling cycle, whereas their neighbours towards the upper right are affected by a progressively larger, locally variable temporal drift (dashed line below each experimental trace), which accumulates over the acquisition and raises the time-averaged error up to 40.12 °C over a distance of only a few voxels. Isolated spikes in the measured signal , most likely generated by RF artifacts, are circled in red. The spatial scale over which the discrepancy varies is incompatible with a thermal origin and identifies these residuals as measurement artefacts. **(c)** Distribution of the voxel-wise absolute error pooled over all *in vivo* cases (n = 8,782,618 data points), shown on a logarithmic error axis. The distribution is positively skewed: the median absolute error is 1.99 °C and the 95th percentile 8.19 °C, for a mean of 2.80 ± 3.16 °C. The mean is therefore pulled upward by large residuals arising from the localized, identifiable effects illustrated in (a) and (b), rather than by a systematic bias of the model, which would displace the whole distribution.

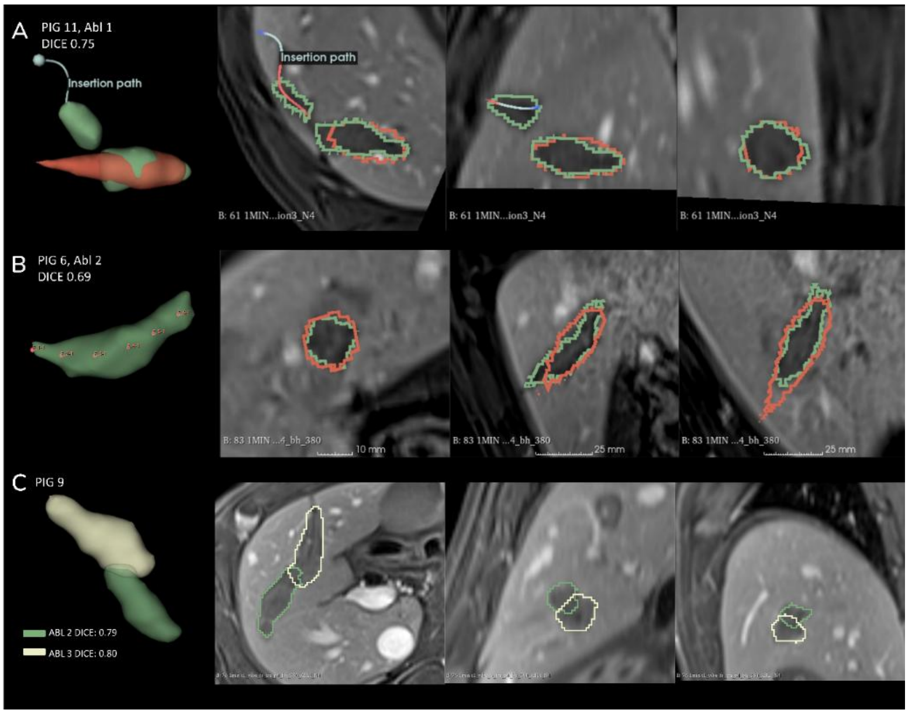



**Supplementary Figure 10: Challenging cases for ablation zone comparison.**

Ground-truth (green) and simulation-based (red) ablation zones overlaid on post-ablation gadolinium-enhanced T1-weighted images. For each case, a 3D rendering of the lesions is shown on the left, followed by axial, coronal, and sagittal views. These cases correspond to the lowest Dice scores in the cohort and illustrate the conditions that make validation difficult: fragmentation of the ablation zone upon needle removal (A), deformation between the planning and post-ablation images (B) and overlapping lesions from adjacent ablations (D). In panel C, the simulation-based contour (red) is omitted for clarity

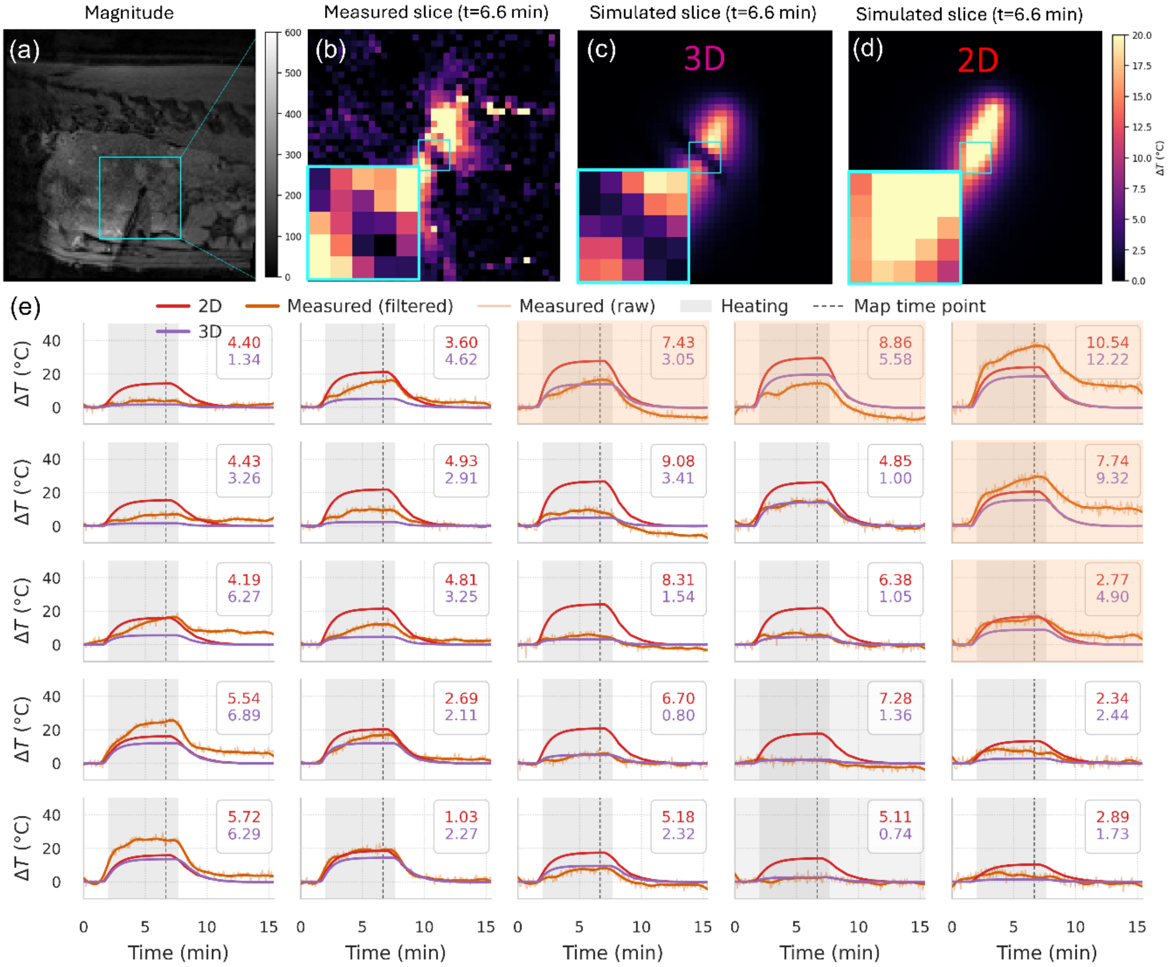


**Supplementary Figure 11. Comparison of measured and simulated temperature time courses in a perivascular region.**Representative *in vivo* case affected by the heat sink effect. **(a)** MR thermometry magnitude image centered on the ablation probe. **(b)** Measured temperature map, **(c)** temperature map simulated with the 3D model, and **(d)**, temperature map simulated with the 2D axisymmetric model all in the same slice at a representative time point (repetition 100, t = 6 min 30 s after the start of the acquisition). The local reduction in temperature caused by the adjacent vessel is clearly visible in both the measured map (b) and the 3D simulation (c), but is absent from the 2D axisymmetric simulation (d), which does not represent the vessel geometry. **(e)** Simulated (2D axisymmetric model: red; 3D model: purple) and measured (orange) temperature as a function of time for each voxel of the 5 × 5 region of interest outlined in blue in (b)-(d). Subplots are arranged to match the spatial layout of the ROI; the MAE of each voxel (°C) is given in the top-right corner of the corresponding plot, and the grey dashed line marks the time point shown in (b)–(d). The same effect is apparent in the temporal curves: agreement with the measured data degrades markedly in the voxels closest to the vessel for the 2D axisymmetric model, whereas the 3D model reproduces the local cooling and maintains a lower MAE across the ROI. Plots with orange-shaded backgrounds represent voxels affected by localized signal drift that were not classified as abnormal during quality control screening. These voxels introduced a maximum time-averaged error of 10.64–12.22 °C in the perivascular ROI, in the upper-right voxel.

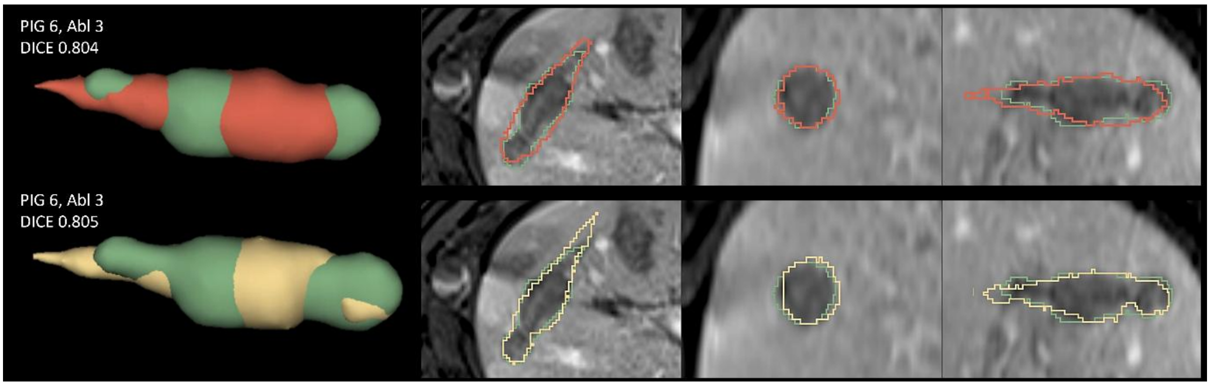


**Supplementary Figure 12.** Comparison of simulated ablation zones with lesions segmented from post-ablation T1-weighted imaging (green). Top row: lesion predicted by the 2D axisymmetric model (red). Bottom row: prediction obtained from the 3D model incorporating blood vessels (yellow).

| Mesh | Number of elements | Element size range (mm) |
| --- | --- | --- |
| **Coarse** | 18,433 | 0.2 – 10 |
| **Fine** | 20,913 | 0.03 – 5.3 |
| **Extremely fine** | 43,604 | 0.002 – 1 |

**Supplementary Table 1**: Mesh characteristic

| Property | Variable | Value | Unit |
| --- | --- | --- | --- |
| **Heat capacity at constant pressure** | Cp | 3617 | J/(kg·K) |
| **Density** | rho | 1050 | $kg/m^3$ |
| **Thermal conductivity** | k | 0.52 | W/(m·K) |
| **Relative permittivity** | $\varepsilon_r$ | 61.3 | 1 |
| **Relative permeability** | $\mu$ | 1 | 1 |
| **Electric conductivity** | $\sigma$ | 1.54 | S/m |

**Supplementary Table 2:** Blood biophysical properties ([3])

| Experimental session (#) | Target Temperature (°C) | Heating duration (min) | Heating power (W) | MAE (°C) | N° Datapoints |
| --- | --- | --- | --- | --- | --- |
| **1** | 60 | 5 | 13 | 1.88 | 72,276 |
| **2** | 60 | 5 | 12 | 4.00 | 46,256 |
| **1** | 60 | 7.5 | 13 | 2.29 | 158,682 |
| **2** | 60 | 7.5 | 9 | 2.31 | 117,348 |
| **1** | 60 | 10 | 13 | 2.48 | 182,592 |
| **2** | 60 | 10 | 9 | 2.84 | 232,128 |
| **1** | 60 | 15 | 12.5 | 2.37 | 533,856 |
| **2** | 60 | 15 | 12.5 | 4.15 | 384,312 |
| **1** | 80 | 5 | 16 | 2.88 | 56,952 |
| **2** | 80 | 5 | 21 | 1.81 | 156,984 |
| **1** | 80 | 7.5 | 16 | 3.00 | 129,273 |
| **2** | 80 | 7.5 | 17 | 2.86 | 138,876 |
| **1** | 80 | 10 | 12 | 3.16 | 202,713 |
| **2** | 80 | 10 | 13 | 2.95 | 219,978 |
| **1** | 80 | 15 | 16 | 3.37 | 620,100 |
| **2** | 80 | 15 | 16 | 2.80 | 584,402 |
| **1** | 100 | 5 | 24 | 3.34 | 94,381 |
| **2** | 100 | 5 | 23 | 2.16 | 51,350 |
| **1** | 100 | 7.5 | 22 | 4.19 | 210,720 |
| **2** | 100 | 7.5 | 27 | 3.40 | 282,416 |
| **1** | 100 | 10 | 20 | 5.96 | 223,572 |
| **2** | 100 | 10 | 23 | 4.70 | 126,336 |
| **1** | 100 | 15 | 23 | 5.45 | 595,812 |
| **2** | 100 | 15 | 23 | 4.37 | 729,408 |

**Supplementary Table 3:** Optimization results for *ex vivo* data

| Animal | ablation | Dice (sim vs GT) | Dice (exp vs GT) | sensitivity (sim vs GT) | sensitivity (exp vs GT) | MAE(°C) | Voxel count |
| --- | --- | --- | --- | --- | --- | --- | --- |
| **Pig 1 (1.5T)** | Abl1 | 0.80 | 0.69 | 0.89 | 0.66 | 3.29 | 416 |
| **Pig 1 (1.5T)** | Abl2 | 0.52 | 0.35 | 0.95 | 0.85 | 4.40 | 1504 |
| **Pig 1 (1.5T)** | Abl3 | 0.85 | 0.7 | 0.89 | 0.76 | 3.06 | 1139 |
| **Pig 1 (1.5T)** | Abl4 | 0.79 | 0.54 | 0.82 | 0.96 | 2.87 | 1374 |
| **Pig 2 (1.5T)** | Abl1 | 0.60 | 0.57 | 0.78 | 0.66 | 2.19 | 3818 |
| **Pig 2 (1.5T)** | Abl2 | 0.81 | 0.72 | 0.82 | 0.73 | 1.96 | 2059 |
| **Pig 2 (1.5T)** | Abl3 | 0.79 | 0.79 | 0.69 | 0.75 | 2.79 | 1280 |
| **Pig 2 (1.5T)** | Abl4 | 0.79 | 0.59 | 0.83 | 0.88 | 3.31 | 2889 |
| **Pig 3 (1.5T)** | Abl1 | 0.67 | 0.68 | 0.92 | 0.78 | 3.60 | 1010 |
| **Pig 4 (1.5T)** | Abl2 | 0.70 | 0.43 | 0.79 | 0.95 | 2.71 | 3953 |
| **Pig 4 (1.5T)** | Abl3 | 0.64 | 0.61 | 0.98 | 0.73 | 2.09 | 1747 |
| **Pig 5 (1.5T)** | Abl1 | 0.82 | 0.7 | 0.83 | 0.66 | 2.83 | 2099 |
| **Pig 5 (1.5T)** | Abl2 | 0.68 | 0.53 | 0.87 | 0.87 | 2.64 | 2346 |
| **Pig 5 (1.5T)** | Abl3 | 0.80 | 0.59 | 0.98 | 0.85 | 2.64 | 1396 |
| **Pig 5 (1.5T)** | Abl4 | 0.74 | 0.62 | 0.74 | 0.52 | 3.45 | 2334 |
| **Pig 6 (1.5T)** | Abl2 | 0.73 | 0.69 | 0.86 | 0.83 | 2.73 | 1257 |
| **Pig 6 (1.5T)** | Abl3 | 0.80 | 0.59 | 0.84 | 0.57 | 1.94 | 2657 |
| **Pig 7 (1.5T)** | Abl1 | 0.74 | 0.62 | 0.71 | 0.51 | 2.89 | 1734 |
| **Pig 7 (1.5T)** | Abl2 | 0.80 | 0.63 | 0.77 | 0.5 | 2.29 | 1296 |
| **Pig 7 (1.5T)** | Abl3 | 0.64 | 0.61 | 0.85 | 0.58 | 4.60 | 758 |
| **Pig 8 (1.5T)** | Abl1 | 0.51 | 0.51 | 0.78 | 0.77 | 3.37 | 1684 |
| **Pig 8 (1.5T)** | Abl3 | 0.61 | 0.37 | 0.96 | 0.83 | 2.41 | 1309 |
| **Pig 9 (3.0T)** | Abl1 | 0.82 | 0.58 | 0.86 | 0.42 | 3.41 | 296 |
| **Pig 9 (3.0T)** | Abl2 | 0.79 | 0.7 | 0.95 | 0.74 | 1.76 | 1851 |
| **Pig 9 (3.0T)** | Abl3 | 0.80 | 0.69 | 0.76 | 0.74 | 2.71 | 2153 |
| **Pig10 (3.0T)** | Abl1 | 0.75 | 0.6 | 0.82 | 0.87 | 2.79 | 1404 |
| **Pig 11 (3.0T)** | Abl1 | 0.75 | 0.61 | 0.61 | 0.58 | 2.19 | 1569 |
| **Pig 11 (3.0T)** | Abl2 | 0.78 | 0.65 | 0.82 | 0.53 | 3.54 | 1337 |
| **Pig 11 (3.0T)** | Abl3 | 0.82 | 0.74 | 0.80 | 0.76 | 2.41 | 1309 |
| **Pig 12 (3.0T)** | Abl1 | 0.81 | 0.75 | 0.91 | 0.74 | 3.25 | 732 |

**Supplementary Table 4**: Results obtained from lesion size comparison between simulation-based vs MR thermometry-based tissue damage predictions and the ground truth. The DICE coefficients, sensitivities, MAE and the number of voxels used to compute the are reported.
